# Comparison of conditionally important genes for aerobic and anaerobic growth of *Shewanella oneidensis* MR-1

**DOI:** 10.64898/2026.12.11.773199

**Authors:** Heather Felgate, Leanne Sims, Robin A. Dawson, Sarah Bastkowski, Tom Clarke, Muhammad Yasir, Claire Hill, A. Keith Turner, Ian Charles, Jonathan R. Lloyd, Mark A. Webber

## Abstract

*Shewanella oneidensis* is of great interest for biotechnological research due to its metabolic versatility and extracellular electron transfer capabilities that can be harnessed for bioremediation, metal biorecovery and bioelectrical applications. To help develop new tools to dissect the physiology of this model organism, we describe the generation and interrogation of two TraDIS-*Xpress* libraries (dense transposon mutant libraries with outward-facing promoters included in the transposon), one prepared under aerobic conditions and one under anaerobic, fumarate reducing conditions.

This analysis identified a core set of 291 genes predicted to be essential in both conditions, with a further 52 genes predicted as uniquely essential in the aerobic library and 65 uniquely essential to the anaerobically produced library. Many pathways were involved in aerobic and anaerobic metabolism by *S. oneidensis* MR-1 for which the conditional importance of the requisite genes changed in each library according to the subsequent growth conditions. This conditional essentiality was typified by two coproporphyrinogen III oxidases, *hemN* (oxygen-independent) and *hemF* (oxygen-dependent), which were essential under anaerobic and aerobic library conditions and non-essential under the opposing conditions. Additionally, we observed that each mutant library was better adapted to its original preparation condition and there was a fitness cost when grown in the opposing condition.

As well as informing how *Shewanella* survives in the presence and absence of oxygen this work also shows how appropriate library preparation conditions are essential to correctly interpreting the relative importance of genes during transposon mutagenesis experiments.

**Importance:** In this paper we use TraDIS-*Xpress*, a variation on Transposon Insertion Sequencing which incorporates outward-transcribing promoters within the transposon, to screen for essential genes while simultaneously increasing and decreasing gene expression across the whole genome. To date we have made the densest transposon mutant libraries in *Shewanella oneidensis* MR-1, as well as the only anaerobically prepared transposon mutant library in this bacterium. This offers tremendous potential in understanding how the genetics of this bacterium influence its capacity as a tool for a broad range of biotechnological applications.

## Introduction

*Shewanella oneidensis* is a member of the Gram-negative bacterial family *Shewanellacea,* which typically reside in aquatic environments and respires using a wide range of electron acceptors in the absence of oxygen (Lovley, Phillips et al. 1991, Myers and Myers 1997, Myers, Carstens et al. 2000, Fredrickson, Romine et al. 2008). *Shewanella* is notable for its ability to reduce and precipitate metals and radionuclides, and has led to significant interest in harnessing the bioremediative potential of these processes for the recovery of high value metals (Rajput, Minkina et al. 2021). Central to this metabolic flexibility is a diverse network of carefully regulated electron transfer pathways, which includes the capacity for extracellular electron transfer (EET), and has been studied extensively in the model electroactive bacterium *S. oneidensis* MR-1. Briefly, *S. oneidensis* uses tetraheme cytochromes (FccA and CctA) to transfer electrons from CymA across the periplasm to MtrA, part of the outer membrane-spanning MtrCAB complex (Clarke 2022). Electrons are then shuttled to a large diversity of extracellular terminal acceptors via the decaheme cytochrome MtrC anchored on the cell surface (Saffarini, Blumerman et al. 2002, Beblawy, Bursac et al. 2018, Clarke 2022, Lovley and Holmes 2022, Morales-Florez, Lockwood et al. 2025). These bacteria can only use a limited number of carbon sources under anoxic conditions, typically lactate, formate, or pyruvate (Beblawy, Bursac et al. 2018), though many more carbon sources can be used under oxic conditions (Beblawy, Bursac et al. 2018).

*Shewanella* spp. sense and respond to a range of redox conditions using a complex network of regulators, including the cAMP receptor protein (CRP) (Beblawy, Bursac et al. 2018)), the three-component Arc system (*arcS, hptA, arcA)* (Partridge, Sanguinetti et al. 2007, Hirose, Kasai et al. 2018), and the *fnr* system (previously *etrA*) (Cruz-García, Murray et al. 2011). Respiratory electron transport under these varying conditions requires a range of quinones and cytochromes, with ubiquinone-8 (UQ-8) and menaquinone-7 (MQ-7) acting primarily in the presence and absence of oxygen, respectively (reviewed by Beblawy, Bursac et al (2018)).

High-density transposon mutant libraries have the potential to unpick the complex web of regulatory systems and metabolic pathways used by *S. oneidensis* MR-1, a key step in maximising the biotechnological potential of this strain through engineering biology. There are a handful of papers describing *S. oneidensis* mutant libraries using Transposon Insertion Sequencing (TIS) methods. Brutinel and Gralnick (2012) created libraries with ∼ 50,000 Tn5 insertions, while knock-out sudoku methods were utilised by Baym, Shaket et al. (2016), each aiming to identify essential genes and gene functions. TIS libraries are often made under aerobic conditions, though they may subsequently be used to study gene importance under aerobic or anaerobic conditions.

In this study we describe the generation of TraDIS-*Xpress* (Transposon-Directed Insertion Sequencing with Expression) libraries in *S. oneidensis* MR-1. TraDIS-*Xpress* is a variation of TIS which incorporates outward-transcribing promoters within the transposon, allowing screening of essential genes while also simultaneously increasing and decreasing gene expression across the whole genome (Yasir, Turner et al. 2020). Our libraries were produced in both aerobically and anaerobically grown *S. oneidensis* MR-1, containing more than 390,000 and 480,000 unique insertions, respectively, distributed across the chromosome and megaplasmid. These are the densest transposon mutant libraries prepared in this strain to date, giving us the ability to study not only the essential genes for aerobic and anaerobic growth by *S. oneidensis* MR-1, but also the genes where insertional inactivation affects relative fitness during changing environmental O2 availability. Using these libraries, we also observed the critical importance of the conditions under which large mutant libraries are prepared and their influence on interpretation of the resulting data.

## Results

Oxygen- and library-dependent responses of *S. oneidensis* MR-1 TraDIS-*Xpress* libraries

### Library generation and essentiality calling

Using a suite of Tn5 transposons with 10 native outward-transcribing promoters (Supplementary Table 1), with varying strengths, we generated two TraDIS-*Xpress* libraries in *Shewanella oneidensis* MR-1. The aerobic library was generated by growing *S. oneidensis* to stationary phase under aerobic conditions, transforming the cells with Tn5 based transposomes, followed by recovery in aerobic conditions. The total number of unique insertion sequences (UIS) was mapped across the genome (AE014299: Chromosome. AE014300: Megaplasmid), calculated using QuaTraDIS (https://github.com/quadram-institute-bioscience/QuaTradis) as a total of >390,000 unique mutants (equivalent to an average of 1 insertion every 13.1 bases pairs across the genome, Supplementary Table 2). This library is almost 8x more dense than the aerobic transposon mutant library developed by Yang, Krumholz et al. (2014), which possessed 50,000 unique mutants.

The annotated genome of MR-1 is predicted to contain a total of 4,856 genes which were able to be analysed through TraDIS-*Xpress*. QuaTraDIS called 343 of these genes in the aerobic library as essential (see Materials and Methods). This complement shared 161 that were in common with the previous (Yang) library, which was analysed using transposon insertion frequency analysis (TIFA) (Table 1; Supplementary Table 3). A total of 160 genes labelled as unknown in the TIFA library were identified as essential in our TraDIS-*Xpress* library, with a large proportion (25%) of these genes being 30S (*rpsFGHIJKLMNOPQRSTU*) and 50S ribosomal proteins (*rplDEF rplJKLMNOPQRSTUVWXY* and *rpmABCDEFHIJ)*. Another set of genes now predicted to be essential in aerobic growth are *rnfABCDGE* which encodes an ion (H+ or Na+)-translocating NADH:ferredoxin oxidoreductase (Supplementary Table 4). It is unclear why these genes are essential, suggesting an unknown function for this gene cluster.

**Table 1.** Difference in essentiality called between our *S. oneidensis* TraDIS-*Xpress* library verses the Yang, Krumholz *et al*. (2014) TIFA library. E – Essential; N – Non-essential; U – unknown; A – Ambiguous.

| **TraDIS-*Xpress*** | **TIFA** | **Number of Genes** |
|---|---|---|
| E | E | 161 |
| E | N | 16 |
| E | U | 160 |
| N | N | 2151 |
| N | U | 1303 |
| N | E | 179 |
| U | E | 38 |
| U | N | 34 |
| U | U | 99 |
| A | E | 14 |
| A | N | 15 |
| A | U | 40 |
| **-** | Unmapped | 646 |

**Table 2.** QuaTraDIS comparison outputs specific to the *mtr* gene cluster and key periplasmic cytochromes across the anaerobic (Anaer) and aerobic (Aer) TraDIS-*Xpress* libraries, taken from Supplementary Table 5. Significant differences in mutant abundance between respective control and stress conditions are highlighted in bold.

| Anaer |  |  |  | Aer |  |  |  |
| gene_name | logFC | logCPM | q.value | gene_name | logFC | logCPM | q.value |
|---|---|---|---|---|---|---|---|
| *mtr* gene cluster |  |  |  | *mtr* gene cluster |  |  |  |
| *mtrB* | -0.37 | 6.38 | 0.49 | ***mtrB*** | **0.38** | **7.57** | **0.01** |
| *mtrA* | -0.26 | 5.19 | 0.8 | *mtrA* | -0.05 | 5.28 | 0.91 |
| *mtrC* | -0.44 | 6.07 | 0.38 | *mtrC* | -0.26 | 7.25 | 0.11 |
| *omcA* | 0 | 6.86 | 1 | *omcA* | -0.07 | 7.78 | 0.7 |
| *mtrF* | 0.08 | 5.6 | 0.94 | *mtrF* | 0.22 | 6.73 | 0.23 |
| ***mtrE*** | **-0.84** | **5.77** | **0.01** | ***mtrE*** | **0.3** | **7.6** | **0.03** |
| *mtrD* | -0.28 | 4.05 | 0.85 | *mtrD* | 0.11 | 5.11 | 0.77 |
| Periplasmic cytochromes |  |  |  | Periplasmic cytochromes |  |  |  |
| *cctA* | 0.19 | 4.77 | 0.88 | ***cctA*** | **0.60** | **7.61** | **0.00** |
| *cymA* | -1.13 | 3.28 | 0.48 | ***cymA*** | **-1.67** | **6.61** | **0.00** |
| *fccA* | -1.26 | 3.61 | 0.20 | ***fccA*** | **-2.11** | **6.41** | **0.00** |

Uniquely, we developed a second TraDIS-*Xpress* library in MR-1 where mutants were recovered under anoxic conditions with fumarate as the terminal electron acceptor. QuaTraDIS analysis identified a total of >480,000 unique insertions, equating to in an insertion every 10.7 base pairs (Supplementary Table 2). In this library, a total of 356 essential genes were identified by QuaTraDIS analysis, with 291 core genes deemed as essential across both TraDIS-*Xpress* libraries, giving a 5.06% change in chromosomal gene essentiality between the aerobic or anaerobic libraries (Supplementary Table 4). 52 genes were uniquely essential to the aerobic library and 65 genes uniquely essential to the anaerobic library. 4 essential megaplasmid-encoded genes were identified in the aerobic and anaerobic master libraries, including *repA* (plasmid replication initiation protein), 2 type-II toxin-antitoxin system antidote components, and a hypothetical protein (SO_A0058). A type II DNA methylase system (N-4/N-6) and a further hypothetical protein (SO_A0057) were also deemed as essential in the anaerobic master library (Supplementary Table 4).

Essentiality analysis of each TraDIS-*Xpress* library demonstrated a number of pathways which became conditionally essential or non-essential under each growth condition. For example, *hemF* is a gene encoding the aerobic coproporphyrinogen III oxidase which is involved in heme *b* synthesis under aerobic conditions (Karp, Billington et al. 2019). This is therefore essential in the aerobic library (insertion index = 0.0099) compared to the anaerobic library (insertion index = 0.118, Figure 1a and Supplementary Table 4**Error! Reference source not found.**). Reciprocating this is the *hemN* gene, encoding the coproporphyrinogen III oxidase oxygen-independent gene, which is non-essential in the aerobic library (insertion index = 0.095) but became essential in the anaerobic library (insertion index = 0.008, Figure 1a; Supplementary Table 4**Error! Reference source not found.**).

**Figure 1.**
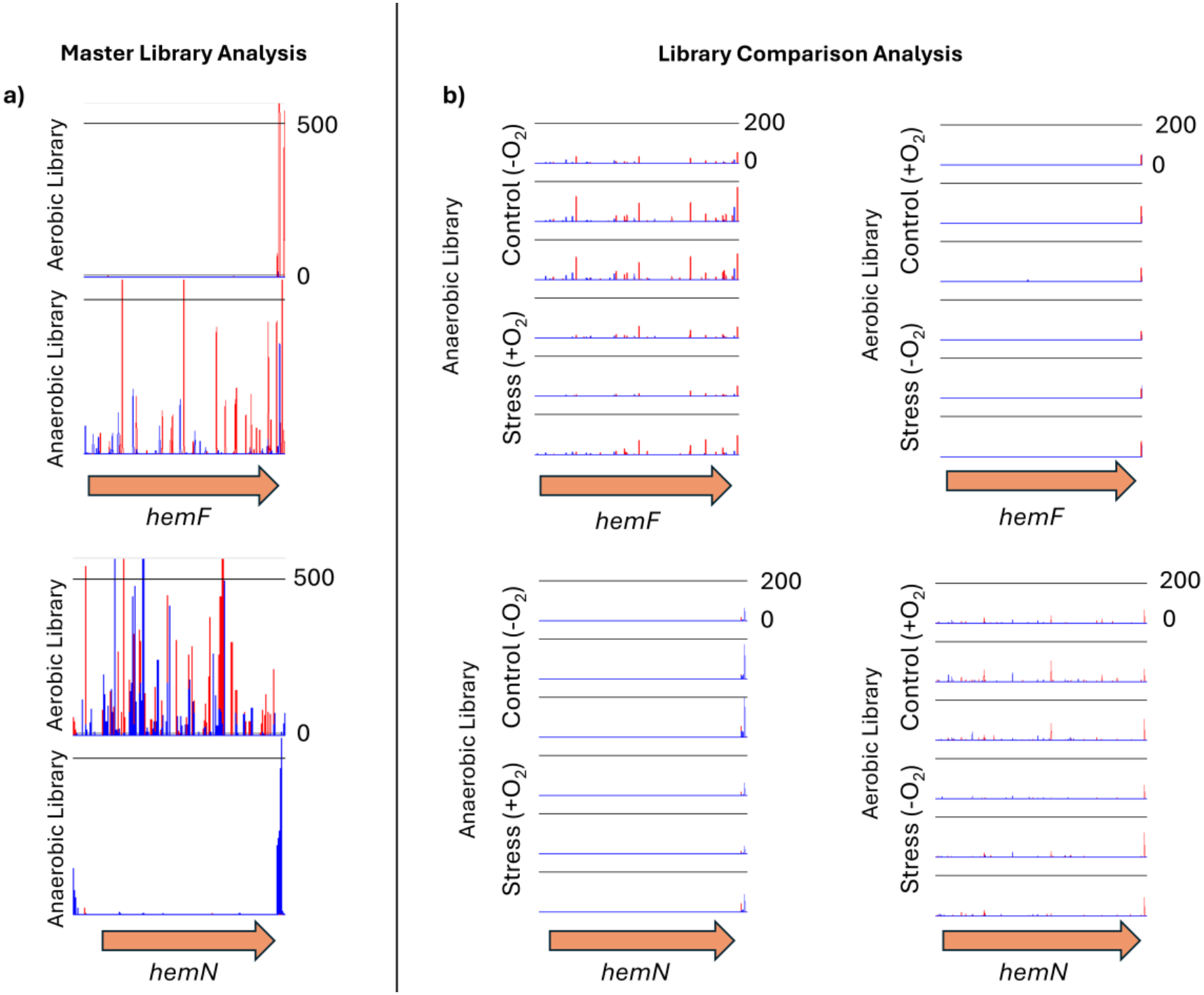
a) QuaTraDIS plot files mapped to the reference genome of *S. oneidensis* (GCF_000146165.2) for the aerobic (top) and anaerobic (bottom) libraries, indicating the essentiality of *hemF* (above) and *hemN* (below). b) QuaTraDIS plots show the *hemF* (above) and *hemN* (below) coding region in the anaerobic and aerobic TraDIS-*Xpress* libraries grown in the presence and absence of oxygen (n=3). Visualised in Artemis (Carver, Berriman et al. 2008). Blue and red indicate transcription to the left or right, respectively, from the Tn-delivered promoter. The scale reflects read counts.

QuaTraDIS analysis also indicated changes in the essentiality of genes involved in oxygen sensing and cytochrome production when these libraries were prepared under anaerobic or aerobic conditions. Our anaerobic library shows *crp* (cAMP receptor protein) to be protected (insertion index = 0.017) compared to the aerobic library (insertion index = 0.058) (Supplementary Table 4). The *ccm* gene cluster, encoding cytochrome *c* maturation, was also protected in the anaerobic library, characterised by changes in insertion indices of the protected genes (*ccmABCDEFGH*) ranging from -0.008 to -0.027. Notably excluded were *scyA* (encoding a periplasmic monoheme cytochrome) and *ccmI* (apo-cytochrome *c* chaperone), which each had greater changes in insertion indices of 0.02 and 0.04, respectively.

### Growth of the libraries with and without oxygen

To explore how library creation conditions impact downstream analysis, both libraries were grown with and without oxygen to identify genes whose mutant abundance changes during the switch to aerobic and anaerobic respiration (fumarate reduction). Both libraries showed evidence for being better adapted to the cognate conditions in which they were prepared. Growth of the aerobic library was accompanied by an extended lag period (6 hours) in the absence of oxygen, coupled with a lower final OD (600 nm) (1.04±0.08, compared to 1.30±0.02 after aerobic growth). An extended lag period was not observed when the anaerobic library was grown anaerobically, however there was a 12-hour lag when this library was grown aerobically (Figure 2a). In both cases, there was a significant difference (p= 0.002) in the growth of the libraries when stressed, relative to the respective unstressed controls (Figure 2b). Mutant frequencies from the libraries under these growth conditions were analysed using Generalised Linear Model (GLM) analysis and QuaTraDIS comparison analysis. The key difference between these techniques is that QuaTraDIS performs individual pairwise comparisons between control and individual stress conditions, identifying significant changes in transposon insertion abundance (see Materials and Methods), while GLM considered all 12 samples (triplicated Aerobic library: Aerobic growth, Aerobic library: Anaerobic growth, Anaerobic library: Anaerobic growth, Anaerobic library, Aerobic growth) and predicts how each library relates to the others in terms of responsive genes.

**Figure 2.**
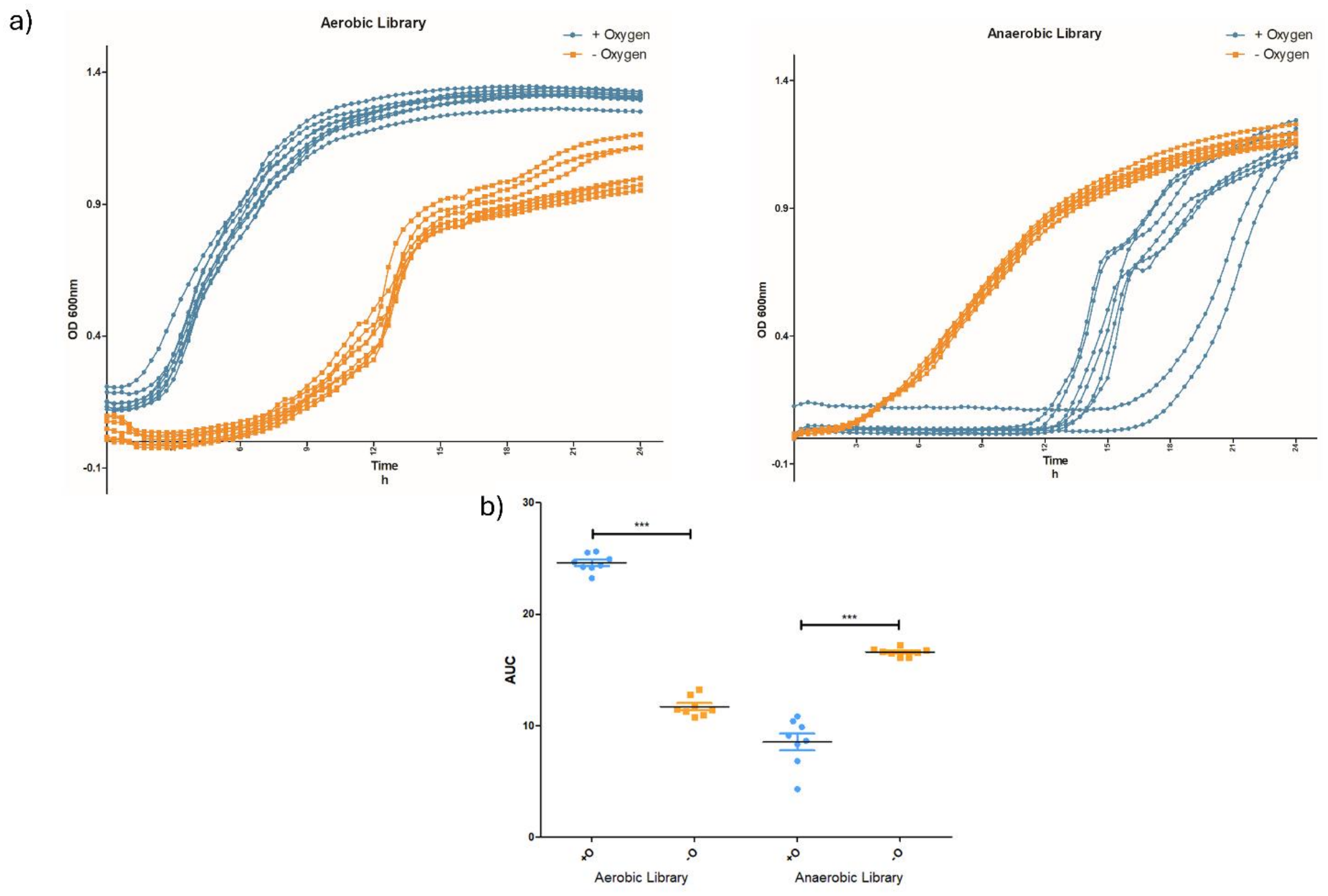
a) Growth of *S. oneidensis* MR-1 TraDIS-*Xpress* libraries (OD600nm) over 24 hours under anaerobic (orange) or aerobic (blue) conditions. Data are presented for 8 biological replicates. b) Area Under Curve (AUC) (OD600nm /hour) calculated from growth curves of the aerobic and anaerobic libraries. These were grown in the presence (+O, blue circles) and absence (-O, orange squares) of oxygen. Coloured bars indicate the standard error and the mean is indicated with the black line. *** refers to p value of 0.002 (Mann-Whitney Test).

### Distinct responses of TraDIS-*Xpress* libraries to aerobic and anaerobic growth

Comparisons of the genes under selective pressure in each library across the conditions by GLM analysis clearly showed that the starting library conditions led to profound differences in the abundance of mutants during anaerobic growth (Figure 3). This highlights the critical importance of library preparation conditions in determining potential responses of mutant libraries. For example, mutations in *aceEF* (pyruvate dehydrogenase) were poorly tolerated during aerobic growth of either library (Figure 3), while mutations in *dld* (D-lactate dehydrogenase) were well tolerated during anaerobic growth of the aerobic library. Mutations within the formate dehydrogenase genes *fdhBC*_1 were well tolerated when the anaerobic library was grown anaerobically. Curiously, mutations in *rrf* (5S rRNA) were predicted to provide a fitness advantage during aerobic growth compared to anaerobic growth in the anaerobic library.

**Figure 3.**
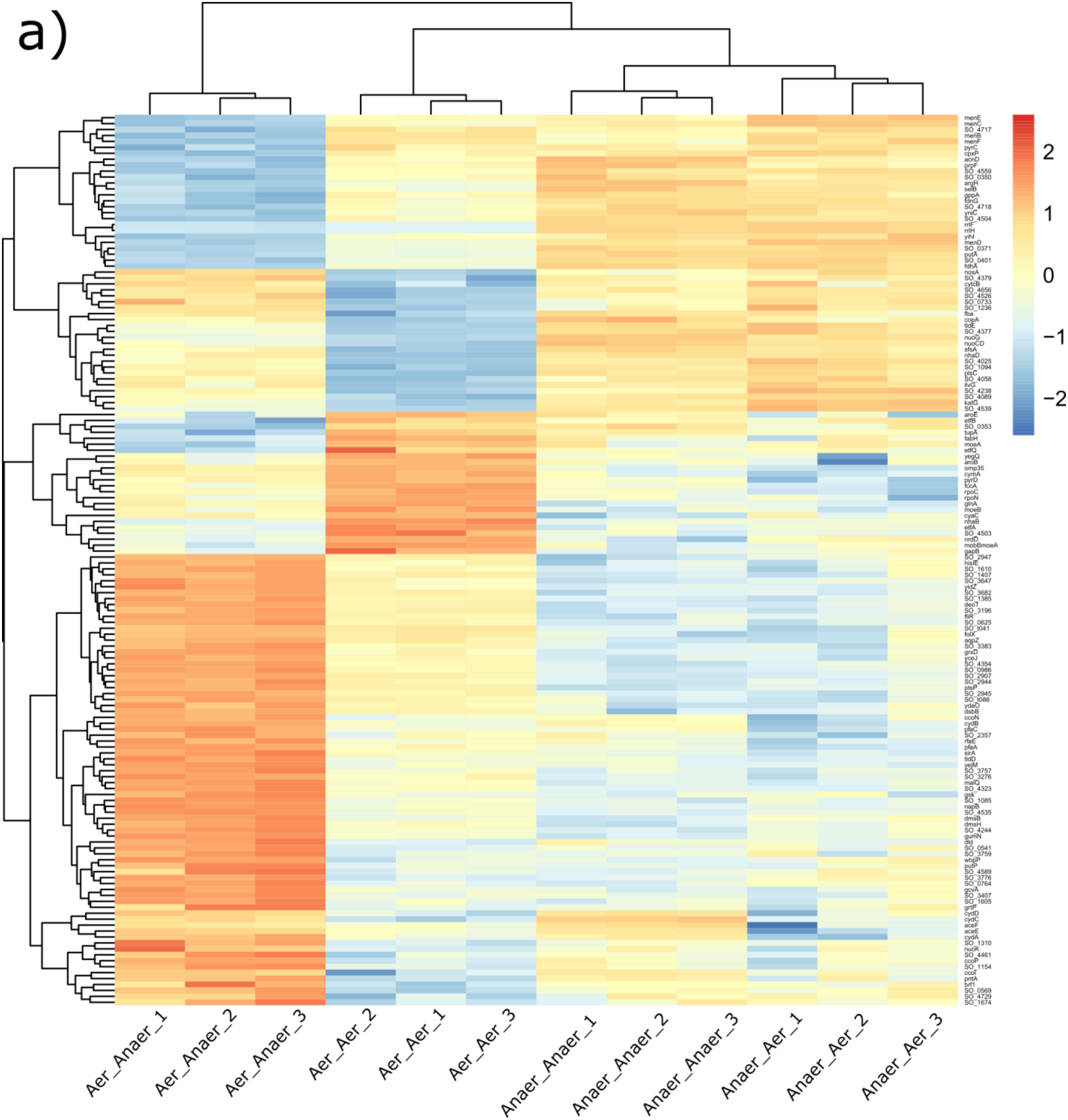
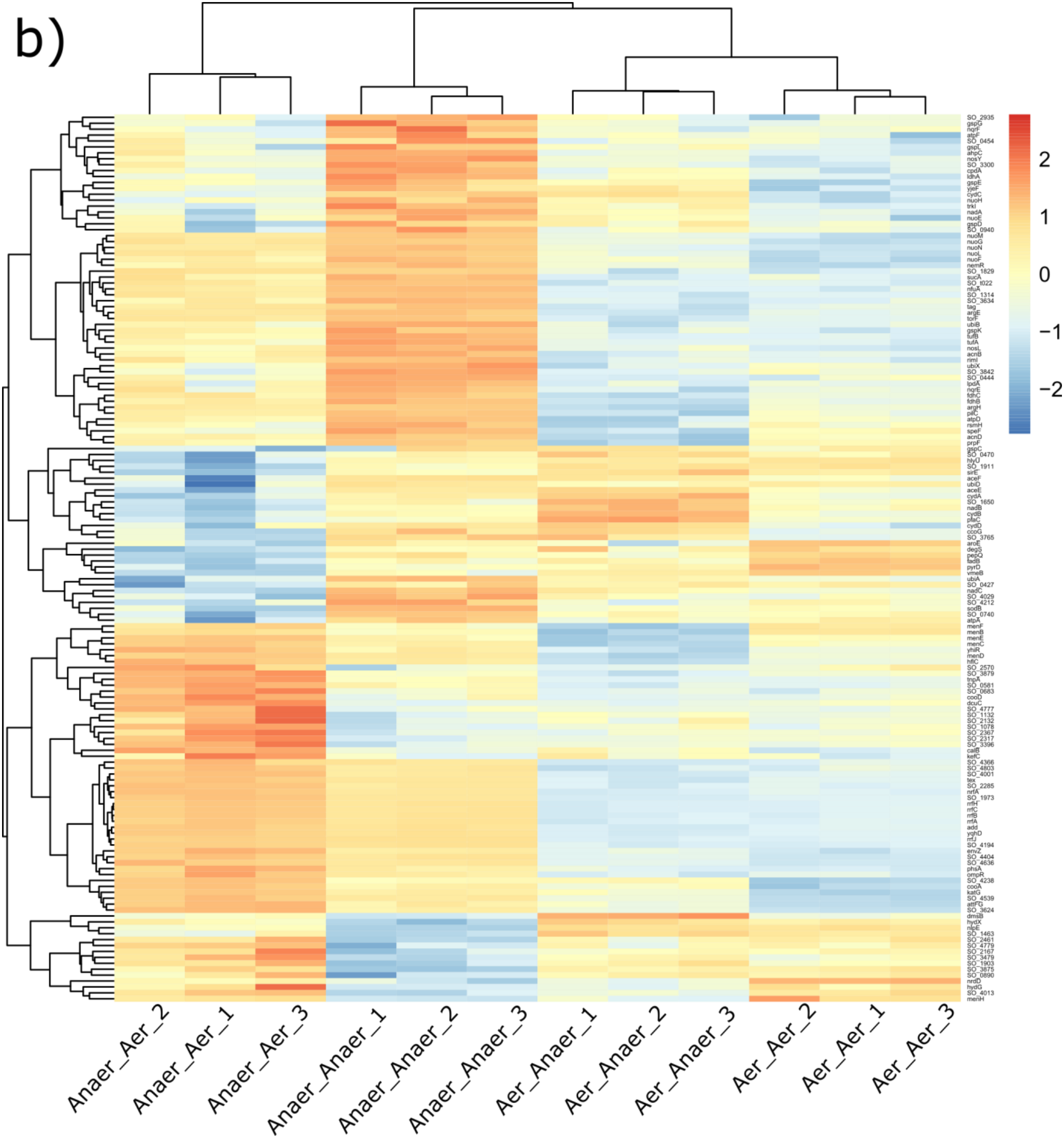
150 most significant genes identified through Generalised Linear Model (GLM) analysis for the a) aerobic library and b) anaerobic library in response to growth under anaerobic conditions. Colours represent logCPM in reads corresponding to Tn5 insertion mutants. Labels present the library preparation condition, the specific growth condition, then the biological replicate (e.g. Anaerobic library, Aerobic Growth, Replicate 1: Anaer_Aer_1).

Genes involved in electron transport and central metabolism typified the library-specific differences in responses. *nuo* (NADH-ubiquinone oxidoreductase) mutant abundance decreased within the aerobically prepared library in response to either aerobic or anaerobic growth, indicating poor tolerance for these mutations. Conversely, the abundance of these mutants was enriched in the anaerobic library in response to anaerobic growth (Figure 3), indicative of a relative competitive advantage. The abundance of *ubi* gene mutants (ubiquinone biosynthesis) was largely unchanged due to anaerobic growth within the anaerobic library (Figure 3b) and were absent from the aerobic library analysis. The functionally related *men* gene mutants (menaquinone biosynthesis) showed an opposing trend, as these mutations were well tolerated during aerobic growth of the anaerobic library and poorly tolerated in the anaerobic growth of the aerobic library. Additional mutants across genes involved in electron transport (*nha, nrd, coo*) responded according to expectations in response to anaerobic growth.

GLM analysis identified the genes which had the most significantly different responses to anaerobic growth between each library (Figure 4). Mutations in core electron transport chain (ETC) processes, such as ubiquinone and menaquinone biosynthesis, had relatively small differences between libraries, suggesting that the differences in importance for anaerobic growth were not library-specific. Conversely, *nqrC* mutant abundance (NAD^+^-translocating NADH-quinone reductase) demonstrated smaller and larger responses to anaerobic growth in the aerobic and anaerobic libraries, respectively. Greater responses in anaerobic growth were also observed in the anaerobic library for mutants of *acnD, prpF*, and formate dehydrogenase genes (*fdhABC, fdnH*).

**Figure 4.**
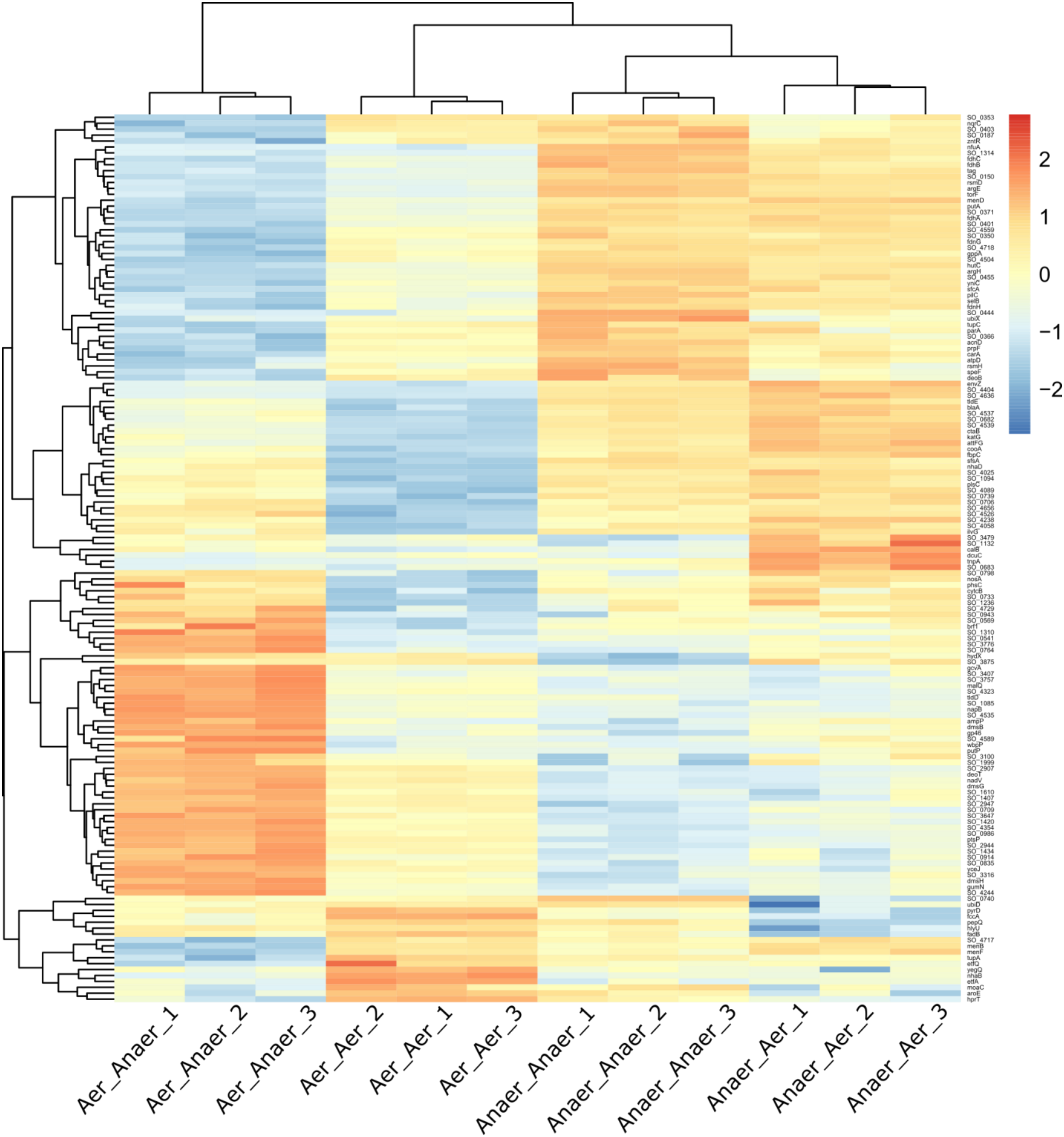
The 150 most significant genes identified through Generalised Linear Model (GLM) analysis of the interaction between library origin (aerobic or anaerobic) and growth oxygen availability. The heatmap displays gene-wise scaled logCPM values of Tn5 insertion-associated sequencing reads. Labels present the library preparation condition, the specific growth condition, then the biological replicate (e.g. Anaerobic library, Aerobic Growth, Replicate 1: Anaer_Aer_1).

### QuaTraDIS analysis of transposon mutant abundance in response to aerobic and anaerobic growth with lactate and fumarate

When QuaTraDIS was used to identify detailed differences between pairs of conditions, distinct responses were again observed according to the library preparation condition. For example, the essentiality of *hemN* under anaerobic conditions resulted in *hemN* mutants being undetectable in the anaerobic library control (Figure 1b). As a result, *hemN* mutants remained absent even under the non-essential aerobic growth condition. The opposite was true for *hemF* (oxygen-dependent). As such, both libraries were required to fully study gene essentiality during aerobic and anaerobic growth by *S. oneidensis* MR-1. QuaTraDIS analysis indicated that the abundance of mutants in key genes specific to the tested growth conditions (i.e. LB supplemented with fumarate and lactate) in each library responded largely as expected to the varying levels of oxygen.

#### Aerobic and anaerobic metabolic signals

The abundance of mutants with impaired lactate oxidation (*dld* or *lldEFG,* encoding D-lactate and L-lactate dehydrogenases, respectively) did not change significantly when the anaerobic library was grown aerobically (q>0.05). *dld* and *lldF* mutants were significantly more abundant when the aerobic library was grown anaerobically (LFC 0.97 and 1.28, respectively, q≤0.05), though plot files clearly indicated that mutations in *lldEFG* in particular were not well tolerated in the anaerobic library (Supplementary Figure 1). The aerobic conversion of pyruvate to lactate was indicated by the significantly lower abundance of *aceEF* mutants (pyruvate dehydrogenase complex) under anaerobic library stress conditions (LFC -3.69 and -4.38, q≤0.05) compared to the control (Supplementary Table 5, Supplementary Figure 2). Use of the TCA cycle during aerobic growth was similarly evident, as *sucAB* (2-oxoglutarate dehydrogenase) and *acnB* (aconitate hydratase) were essential to the aerobic master library (Supplementary Table 4). The abundance of *sucAB* and *acnB* mutants decreased significantly when the anaerobic library was grown aerobically (LFC -2.09 & -2.42, respectively) (Supplementary Table 5, Supplementary Figure 3). One instance of altered fitness resulting from increased transcription of a TCA cycle-encoding gene was predicted (Supplementary Figure 3). Tn insertions upstream of *acnB* (aconitate hydratase), indicative of increased *acnB* gene transcription, reduced comparative fitness when the aerobic library was grown anaerobically (LFC -1.81, q≤0.05) (Supplementary Figure 3, Supplementary Table 5).

Mutants in TCA-cycle encoding genes did not cause significant fitness detriments when the aerobic library was grown anaerobically (Supplementary Table 5). Two routes of pyruvate metabolism were indicated under anaerobic growth conditions. Acetate generation by Pta (phosphoacetyltransferase) and AckA (acetate kinase) was strongly indicated by the visible lack of mutants in these genes in the anaerobic library control or stress conditions (Supplementary Figure 2b). Additionally, the conversion of pyruvate to formate by pyruvate-formate lyase was indicated by the significant fitness detriment of *pflA* mutants compared to the aerobic library control (LFC =1.53, q≤0.05). Accordingly, onward oxidation of formate to CO2 was indicated, as formate dehydrogenase mutants (SO_4509-5411 (*fdh_1*) and SO_4513-4515 (*fdh_2*)) exhibited specific fitness effects under aerobic and anaerobic library conditions. There was a significant reduction in *fdhABC_2* mutant survival under anaerobic stress compared to the aerobic control (LFC -0.91 to -1.25), while *fdhC_1* mutants became significantly more abundant under the same condition (LFC 0.51, q≤0.05). Conversely, Tn insertions in *fdhABC_1* caused a loss of fitness during aerobic stress of the anaerobic library, as these mutants were significantly less abundant compared to the control (LFC -0.39 to -0.72, q≤0.05; Supplementary Table 5), while *fdhA_2* mutants became significantly more abundant (LFC 0.46, q≤0.05). Despite the apparent specific importance of each Fdh under aerobic (Fdh_1) or anaerobic (Fdh_2) conditions, respectively, putative oxygen tolerance residues Y776 and T927 (see discussion) were identified in both FdhA_1 and FdhA_2. The *fdh* gene cluster was located with genes encoding potential chaperones and maturation factors (SO_4503-4506). Tn insertions in these accessory genes (SO_4503-SO_4506) significantly reduced comparative fitness when the aerobic library was grown under anaerobic stress (LFC -1.11 to -1.28; Supplementary Table 5), though visual inspection of insertion patterns indicated that these genes were important under both anaerobic library conditions (Supplementary Figure 4).

#### Aerobic and anaerobic electron transport signals

TraDIS-*Xpress* data conformed to expectations of electron transport gene importance under aerobic and anaerobic library conditions. Mutations in fumarate reductase, the terminal reductase during anaerobic respiration with fumarate used in this study (see discussion), incurred a significant fitness detriment when the aerobic library was grown under anaerobic conditions (LFC -2.11, q≤0.05). Notably, none of the insertions tolerated in *fccA* targeted the cytochrome c_3_ domain (Supplementary Figure 5). Curiously, *fccA* was deemed as non-essential in each master library and fewer mutants were observed in the aerobic library compared to the anaerobic library (Δins index = 0.006, Supplementary Table 4). *cymA* was similarly important under the anaerobic stress condition (LFC -2.11, q≤0.05), while mutants of the periplasmic small tetraheme cytochrome (STC, encoded by *cctA*) experienced a relative fitness benefit compared to the aerobic library control (LFC 0.60, q≤0.05) (Supplementary Figure 6).

Mutants in the *cco* gene cluster (*cbb*_3_-type cytochrome *c* oxidase) were significantly more abundant during anaerobic growth of the aerobic library, compared to the control (LFC 1.19 to 2.41, q≤0.05), but only *ccoO* mutants exhibited significantly lower abundance under the aerobic stress condition (LFC – 2.00, q ≤0.05). Mutants in the *cydABX* gene cluster (*bd*-type quinol oxidase) exhibited significant and opposing changes in abundance under each library stress condition (LFC -2.07 to -2.16 during aerobic growth of the anaerobic library and LFC 2.12 to 3.03 during anaerobic growth of the aerobic library). These data were indicative of the importance of certain oxidases during growth specifically with oxygen. *nuoA-M*, encoding NADH-ubiquinone oxidoreductase, were non-essential in both master libraries, and Tn insertions were well tolerated when the aerobic library was challenged with anaerobic conditions (LFC 0.60 to 1.40, q≤0.05) (Supplementary Table 5). Conversely, most *nuo* mutants were less fit (LFC -0.42 to -1.22, q≤0.05) when the anaerobic library was challenged with aerobic conditions. The *ubi* gene cluster, encoding UQ-8 biosynthesis, was largely essential in the aerobic master library, and was significantly protected when the anaerobic library was challenged with aerobic growth. *ubiA* mutant abundance (4-hydroxybenzoate octaprenyltransferase) decreased by a LFC of -5.97 under these conditions, the third greatest reduction compared to the control in this library. The reverse was true for *menABCDEFH*, encoding MQ-7 biosynthesis, as mutant abundance significantly decreased when the aerobic library was challenged with anaerobic growth (LFC -0.66 to -2.33). No significant change in *ubiE/menG* mutant abundance was detected under the same conditions, though visual inspection of plot files demonstrated that insertions in this gene were tolerated under none of the anaerobic library conditions.

Genes encoding ATP synthase (*atpABCDEFGHI*) were all deemed as non-essential in the anaerobic master library (Supplementary Table 4), while only *atpF* was essential to the aerobic library (insertion index 0.002). This was corroborated by the reduced comparative fitness of *atpF* (ATP synthase F0 B subunit) when the anaerobic library was grown aerobically (LFC -3.40, q ≤ 0.05) (Supplementary Table 5). Counterintuitively, *atpD* mutant abundance was significantly lower under both aerobic (LFC -3.63, q ≤ 0.05) and anaerobic (LFC -2.78, q ≤ 0.05) library stress conditions when compared to the respective controls, suggesting impaired fitness during changing oxygen conditions. Mutations in *atpH*, encoding the ATP synthase F1 delta subunit, reduced comparative fitness, with significantly fewer mutants being observed when the aerobic library switched to anaerobic growth (LFC -4.61, q ≤ 0.05). The importance of the *atp* gene cluster overall was clearly indicated by the very low number of Tn insertion counts observed across QuaTraDIS plots.

Genes encoding the Mtr complexes (*mtrABCDEF, omcA)* were deemed non-essential in both master libraries (Supplementary Table 4), and the abundance of Tn insertion mutants for most *mtr* genes did not change significantly between each control or stress condition (Supplementary Table 5). Insertions in *mtrE* resulted in a significant competitive disadvantage when the anaerobic library was stressed by aerobic growth (LFC -0.84, q≤0.05). Overall, visual comparison of TraDIS plots clearly demonstrated that substantially fewer *mtr* mutants were tolerated when the TraDIS-*Xpress* library was prepared anaerobically (Supplementary Figure 7).

#### Aerobic and anaerobic transcriptional regulation signals

*arcA, arcS,* and *hptA,* encoding the 3-component Arc regulatory system in *S. oneidensis* MR-1, were non-essential in both master libraries (Supplementary Table 4). Very few *arcS* (encoding the Arc system sensory kinase) mutants survived when the anaerobic library was grown aerobically, while significantly more were identified under anaerobic stress (LFC 1.01, q≤0.05; Supplementary Figure 8). *arcA* and *hptA* mutant abundance did not vary significantly between either library’s control or stress conditions (q>0.05) (Supplementary Table 5).

*crp* (cAMP-responsive regulator of catabolite repression) mutants were less abundant when the aerobic library was grown anaerobically (LFC = -1.25, q≤0.05; Supplementary Table 5), and very few read counts were detected only in a single replicate of the anaerobic master library (Supplementary Figure 9). Tn insertions upstream of *crp* may result in increased *crp* gene expression from the outward-facing promoter in the aerobic library control. Under anaerobic stress, mutants containing these insertions were significantly less abundant (LFC -2.58, q≤0.05). Mutants in *cpdA* (cyclic 3’ and 5’-adenosine monophosphate phosphodiesterase) exhibited significant and opposing changes in abundance with aerobic (LFC -3.61, q≤0.05) and anaerobic (LFC 1.66, q≤0.05) stress conditions, indicative of a key role during aerobic growth. *cyaC* mutants (adenylate cyclase) instead exhibited significant growth detriments (LFC -1.63, q≤0.05) when the aerobic library was grown anaerobically, and QuaTraDIS plots revealed remarkably few UIS under all anaerobic library conditions.

The *fnr* gene (oxygen-responsive transcriptional regulator of anaerobiosis response) was deemed essential in the anaerobic master library (Supplementary Table 4) and its mutants in the aerobic library were impaired during growth under anaerobic stress (Supplementary Figure 10), significantly reducing their abundance compared to the control (LFC -2.43, q≤0.05; Supplementary Table 5).

#### Plasmid-encoded genes

Tn insertions within the *S. oneidensis* MR-1 megaplasmid gave little coherent information about the critical genes necessary for aerobic vs. anaerobic growth, likely due to the megaplasmid being relatively unimportant for these core processes. Nearly half of all plasmid-encoded genes which were essential to the master libraries (Supplementary Table 4) or experienced significantly different Tn mutant abundances across comparisons (Supplementary Table 5), encoded hypothetical proteins (19/44), indicating underappreciated functional roles. When the aerobic library was placed under anaerobic stress, a range of genes were preferentially inactivated including plasmid replication (SO_A0006), DNA repair (SO_A0012-13), and chemotaxis (SO_A0106) (Supplementary Table 5).

Mutants with Tn insertions in the intergenic space between *repA* and SO_A0002 were heavily enriched, particularly in the aerobic library control and stress conditions (Supplementary Figure 11). Although no verified coding sequences are present, 6 putative open reading frames (ORFs) were identified within this 1600 bp region, termed ORF1-ORF6. Two of these ORFs were recognised as hypothetical proteins by BLASTp (ORF1 and ORF3). The putative ORF3 appeared to be essential in the anaerobic library, while the putative ORF1 was potentially upregulated by 5’ forward-facing Tn insertions in the anaerobic library.

## Discussion

Using high-density TraDIS-*Xpress* libraries prepared under aerobic and anaerobic conditions, we demonstrated significant impacts on the predicted importance of genes according to the initial library preparation conditions. Changes in the abundances of mutants in certain highly conditionally important genes could not be accurately analysed when using the non-cognate starting library (e.g. *hemN, hemF, crp, sucAB, lpdA, aceEF*). Previous studies prepared *S. oneidensis* MR-1 libraries under stated aerobic conditions or unstated conditions, though these libraries were subsequently used for both aerobic and anaerobic experiments (Groh, Luo et al. 2005, Oh, Fung et al. 2010, Brutinel and Gralnick 2012, Yang, Krumholz et al. 2014). Differences in essentiality calling between the aerobic TraDIS-*Xpress* and TIFA libraries were likely due to the differing numbers of mutants and differing analysis techniques.

### Aerobic and anaerobic metabolism by MR-1

*S. oneidensis* MR-1 employs distinct metabolic pathways according to oxic or anoxic growth. LldEFG and Dld lactate dehydrogenases oxidise L- and D-lactate, respectively, with Dld serving in concert with LdhA (fermentative lactate dehydrogenase) to produce lactate from pyruvate (Kasai, Suzuki et al. 2019). *ldhA* mutants exhibited the greatest fitness cost under aerobic conditions, contrary to expectations, given that LdhA activity was reported under electron acceptor limitation (Nakagawa, Kouzuma et al. 2015). Brutinel and Gralnick (2012) demonstrated a preference for D-lactate utilisation under aerobic conditions. *dld* transcription was previously increased during oxygen limitation (Barchinger, Pirbadian et al. 2016), but based on our TraDIS-*Xpress* data, we suggest a preference for L-lactate utilisation during anaerobic growth of *S. oneidensis* MR-1. Pyruvate utilisation by pyruvate dehydrogenase (*aceEF*) coupled with energy generation by NADH dehydrogenases (*nuo, nqr1*) was evidently required under aerobic conditions, consistent with previous reports (Pinchuk, Geydebrekht et al. 2011, Hirose, Kasai et al. 2018, Madsen and TerAvest 2019), leading to the formation of acetyl-CoA for integration into the TCA cycle. As expected under aerobic conditions, mutants of TCA cycle-encoding genes experienced significant fitness detriments. The key exception was *gltA* (citrate synthase), for which the functional redundancy with *prpC* (2-methylcitrate synthase) was previously established (Brutinel and Gralnick 2012). Mutants in *pflAB* were rare under all conditions, and these genes became essential during anaerobic growth, consistent with formate utilisation in the absence of aerobic metabolism and the TCA cycle (Kane, Brutinel et al. 2016), but also indicating the generation and metabolism of formate in the presence of oxygen. Hirose et al. (2018) made a similar observation when studying current generation using a high potential electrode. The fitness drawbacks experienced by *fdh_1* mutants during aerobic growth were surprising considering the observations of Hirose, Kasai et al. (2018) and Barchinger, Pirbadian et al. (2016) that *fdhABC_1* transcription was decreased in response to high electrode potential and increased in response to O2 limitation, suggestive of a role in the absence of oxygen or with a low potential electron acceptor. We report for the first time the significant fitness detriments incurred by deletion of each *fdh* copy under specific oxic/anoxic conditions, suggesting differing mechanisms of formate utilisation depending on environmental conditions. However, based on comparisons with an anaerobic FDH from *Desulfovibrio vulgaris Hildenborough* (AE017285), Liu, Zhang et al. (2026) proposed two key residues which indicated oxygen tolerance in FdhABC_1 of *S. oneidensis* MR-1, Y776 and T927. The same oxygen tolerance residues were identified in FdhABC_2 (not shown), suggesting that both enzymes could be functional in the aerobic library control and anaerobic library stress conditions.

### Aerobic and anaerobic electron transport

The *ubi* and *men* genes were specifically protected under aerobic and anaerobic growth, respectively, consistent with the preferential use of UQ-8 and MQ-7 during aerobic and anaerobic respiration (Venkateswaran, Moser et al. 1999). *ubiE/menG* mutant abundance was not significantly affected by aerobic or anaerobic growth, consistent with its dual role in ubiquinone and menaquinone biosynthesis (Søballe and Poole 1999). *S. oneidensis* MR-1 possesses four NADH dehydrogenases; *nuo* (SO_1009-SO_1021), nqr1 (SO_1103-1108), nqr2 (SO_0902-0907) *and ndh* (SO_3517). Previous studies demonstrated the functional overlap of the *nuo* and *nqr1* gene products in *S. oneidensis* MR-1 to support NADH regeneration during both aerobic and anaerobic growth (Duhl, Tefft et al. 2018, Madsen and TerAvest 2019). While, these studies were not conducted under fumarate reducing conditions, the fitness detriments of *nuo* and *nqr1* mutations specifically under aerobic TraDIS-*Xpress* conditions supported NAD^+^ regeneration by NADH dehydrogenase activity. These same mutations conferred fitness advantages under anaerobic conditions, suggesting that the transport of respiratory electrons by NADH dehydrogenases was not required, consistent with Hunt, Flynn et al. (2010). Instead, electrons from lactate oxidation (LldEFG) for were likely transferred to the periplasm and subsequently transferred to MQ-7 and (Kane, Brutinel et al. 2016, Beblawy, Bursac et al. 2018). *S. oneidensis* MR-1 TraDIS-*Xpress* libraries likely adopted substrate-level phosphorylation to support anaerobic energy generation (Hunt, Flynn et al. 2010), differing from the observations of Hirose et al. (2018), who reported that ATP generation (*atp*) and NADH regeneration remained important across a range of electrode potentials. A key difference was the requirement of the Hirose experiment for EET, while the fumarate reducing system used here necessitated CymA and FccA during anaerobic growth (Maier, Myers et al. 2003) and removed any requirement for STC or EET elements. It was therefore curious that the abundance of *cctA* mutants under both anaerobic library conditions remained low. The unexpected fitness benefits incurred specifically through deletion of the porin-encoding genes (*mtrB* and *mtrE*) during anaerobic, fumarate reducing growth may be due to reduced competition for respiratory electrons, thereby making the terminal fumarate reductase more efficient. We hypothesise that the limited effects of other *mtr* gene deletions resulted from the ‘modularity’ of the encoded components observed by Coursolle and Gralnick (2010), (2012). The role of MtrDEF is unclear in *S. oneidensis* MR-1, though the loss of fitness during aerobic growth when *mtrE* was deleted suggests a role in oxidative stress (McLean, Pinchuk et al. 2008).

### Regulation of aerobic and anaerobic metabolism by MR-1

CRP regulates a suite of anaerobic metabolic responses in *S. oneidensis* MR-1 based on cAMP levels (Gao, Wang et al. 2011). In the context of these experiments, regulated systems include D-lactate oxidation by Dld (Kasai, Kouzuma et al. 2017, Hirose, Kasai et al. 2018) and oxidase gene expression (Zhou, Yin et al. 2013). Unsurprisingly, deletion of adenylate cyclase (CyaC) also incurred a significant effect on the anaerobic fitness of *S. oneidensis* MR-1, as previously observed under anaerobic, fumarate reducing conditions (Charania, Brockman et al. 2009). Mutants in *cpdA* (cAMP phosphodiesterase) experienced similarly deleterious fitness effects under aerobic conditions, likely resulting from the suppressive effects of elevated cAMP on the CRP-driven transcription of key cytochromes, including *bd* and *cbb_3_* (Yin, Meng et al. 2016). *crp* was suggested to have limited influence over L-lactate oxidation and pyruvate metabolism (Kasai, Kouzuma et al. 2017), though a Δ*crp* mutant of *S. oneidensis* MR-1 exhibited reduced expression of *pflB* (Barchinger et al. 2016), suggesting its importance in utilising pyruvate. Given the interest in the bioremediative potential of *S. oneidensis* MR-1 though EET, CRP has also received attention for its regulation of *mtrC* and *omcA* expression (Kasai, Kouzuma et al. 2015).

The Arc system (*arcA, hptA, arcS*) regulates both aerobic and anaerobic metabolisms in response to oxygen levels. *arcA* deletions previously resulted in more substantial phenotypic detriments than *arcS* or *hptA* deletions, likely due to the ability of ArcA to autophosphorylate to maintain its own function (Liu, Peña Sandoval et al. 2009, Lassak, Henche et al. 2010). This observation was consistent with the overall low abundance of *arcA* mutants observed across all library conditions. Curiously, *arcS* deletion mutants were selectively enriched in the aerobic library during anaerobic growth, despite the previous observation of impaired anaerobic growth with fumarate in *S. oneidensis* MR-1 Δ*arcS* (Lassak, Henche et al. 2010).

Of tremendous import to anaerobically grown, fumarate reducing *S. oneidensis* MR-1 is Fnr, which aids in the transcription of the key cytochrome-encoding genes *cymA* and *fccA* (Cruz-García, Murray et al. 2011). As such, it was unsurprising that no comparison of *fnr* mutant abundance was available in the anaerobic library, given the initial fitness bottleneck incurred. A total of 42 genes were previously identified in common between the Crp and Fnr regulons (Gao, Wang et al. 2011), highlighting the intricate transcriptional control of *S. oneidensis* MR-1 in response to changing environmental conditions. Mutants in repressors of fermentative metabolism, including the glyoxylate shunt (*tyrR, liuR*) (Barchinger, Pirbadian et al. 2016), exhibited very low abundance under anaerobic conditions in particular, highlighting the importance of transcriptional control over such energy-conserving mechanisms.

The power of TraDIS-*Xpress* in identifying previously unappreciated gene functions is evident in this study of *S. oneidensis* MR-1. The importance of the *mtr* gene cluster during both aerobic and anaerobic growth of *S. oneidensis* MR-1 was indicated, potentially as a method of transient electron storage. This study also invited further investigation into the roles of genes such as *mtrE*. Furthermore, the Rnf gene cluster, required for electron transport between NADH and ferredoxin during growth on low-energy substrates in *Acetobacterium woodii* (Westphal, Wiechmann et al. 2018), was completely essential to *S. oneidensis* MR-1 in both libraries (Supplementary Table 4). This opens a new avenue for research into electron transport by this key electroactive bacterium and highlights the tremendous potential of these libraries for unpicking metabolic pathways.

## Conclusions

To conclude, this paper highlights the different importance of key metabolic pathways for growth of *S. oneidensis* in differing redox conditions (aerobic versus anaerobic). This information provides fundamental new information about the physiology of the organism and can help inform how to engineer variants for growth in different contexts. We also show that there is a profound effect on gene essentiality stemming from the conditions under which transposon mutant libraries are created, and therefore careful consideration should be taken when designing and making these libraries. Although the libraries prepared aerobically and anaerobically were both capable of growth in both the presence and absence of oxygen, there is a risk of incorrectly calling core essential genes as a direct result of the initial genetic bottleneck applied by the library preparation conditions. To date, these are the densest mutant libraries made in *S. oneidensis*, and with the addition of the outward-facing promoter, these TraDIS-*Xpress* libraries are a valuable resource when investigating the intricacies of metabolism, electron transport, and transcriptional regulation by *S. oneidensis* MR-1.

## Methods

### Growth medium

*S. oneidensis* was typically grown on LB (Oxoid) + 5 mM sodium lactate in aerobic conditions. For anaerobic growth, LB was supplemented with 50 mM sodium lactate and 50 mM sodium fumarate, or M72 growth media was used. M72 base contained 5 g/L soy peptone [Merck], 15 g/L casein peptone [Merck], and 5 g/L NaCl, with 1.5 % agar added for solid medium. All media were autoclaved and, where appropriate, a sterile electron acceptor/donor solution was added to a final concentration of 50 mM sodium lactate and 50 mM sodium fumarate and 25 mM HEPES (pH 7.8). For outgrowth of mutants with a Tn5 cassette, the media was supplemented with 10 µg/ml chloramphenicol.

### Construction of TraDIS-Xpress plasmids

10 native *S. oneidensis* MR-1 promoter regions were identified using BPROM (Solovyev and Salamov 2011) and promoter-specific primers were designed (Supplementary Table 1). The plasmid backbone pSG_Tn5Cam_Px (Figure 5) was constructed using Gibson Assembly (NEB), with the Tn5 transposon containing the forward-facing promoter (Px) downstream of a chloramphenicol resistance cassette (Cam). The plasmids created were transformed into DH5α *E. coli* Competent Cells (Invitrogen) using the manufacturer’s protocol. Transformed cells were selected and maintained on LB agar supplemented with 10 µg/ml chloramphenicol, grown in LB medium with 10 µg/ml chloramphenicol and stored in 20% (w/v) glycerol at -80 °C. Plasmids were extracted using Zyppy Plasmid Mini Prep (Zymo) and sequenced with PlasmidsNG (Birmingham, UK).

**Figure 5.**
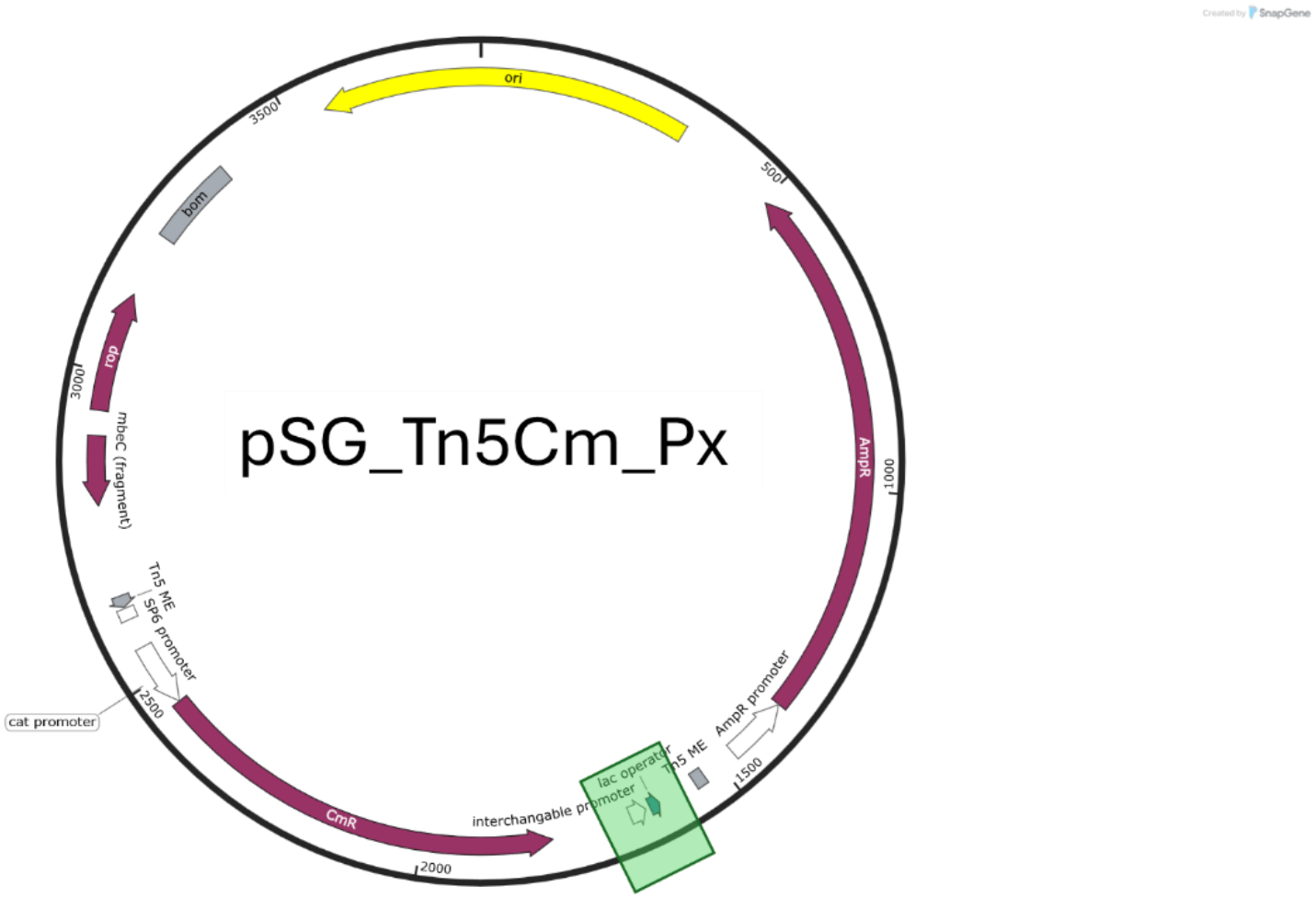
Representation of the pSG_Tn5Cm_Px plasmid visualised with Snapgene software. The green area indicates the region of promoter insertion.

### Preparation of transposomes

The Tn5 transposon consists of the Cm cassette and 1 of 10 native promoters encased in 2 mosaic ends. Transposon DNA was amplified in a total of 200 μl for each of the 10 plasmids with different promoters. In each case, phosphorylated oligonucleotides were used (Supplementary Table 1) using Q5 High Fidelity master mix (New England Biolabs) according to manufacturers’ instructions. PCR products were concentrated with DNA Clean & Concetrator-25 (Zymo) to approximately 200 ng/µl, then a final concentration of 1 mM EDTA and 50% (w/v) glycerol was added before storage at -20 °C. Tn5 transposase and the transposon DNA were incubated at 37 °C for 3 hours, as described previously (Yasir, Turner et al. 2020). The transposomes were immediately used in transformations.

### S. oneidensis electrocompetent cells

Electrocompetent *S. oneidensis* cells were prepared following am adapted method based on Corts, Thomason et al. (2019). Overnight cultures grown in LB broth (2 x 50 mL) were harvested by centrifugation at 3,000 × g for 10 minutes. Each cell pellet was washed in 10 mL 1 M sorbitol and incubated at room temperature for 1 hour. The cells were spun again at 3,000 × g for 10 minutes and pellets resuspended in 5 mL 1 M sorbitol each and incubated for 1 hour before a further wash in 2 mL sorbitol and spin. The pellets were then combined and resuspended in 1.6 mL sorbitol. Aliquots of 80 µl were used per electroporation.

### Transformation of Shewanella oneidensis

Previously made electrocompetent cells were incubated at room temperature with 4 µl of transposomes and transferred to a 2 mm electroporation cuvette (Bio-Rad). The cells were electroporated at 2.5 kV, 25 µF, 200 Ω. Cells were immediately recovered in 1 mL 30 °C SOC media and incubated for 3 hours at 30 °C. Recovered cells were then selected for transposon integration by spreading the cells on LB agar supplemented with 10 µg/mL chloramphenicol and incubated aerobically for 48 hours. For the anaerobic library, cells were recovered in an anaerobic cabinet for 4-5 hours (Concept 400 TriGas), spread onto M72 supplemented with 20 mM sodium lactate, 30 mM sodium fumarate, and 10 µg/mL chloramphenicol, and incubated at 30 °C for 48 hours. Transformed cells were harvested from plates by scraping using LB (aerobic plates) or M72 (anaerobic plates) medium to form suspensions. Cells were spun at 3,000 g for 10 minutes at 4 °C and resuspended in a final concentration of 20% (w/v) glycerol. The libraries were then stored at -80 °C until required.

To make aerobic and anaerobic master libraries, and to make sure all mutants were entered into future experiments, the number of unique insertion sequences (UIS, see analysis of libraries) were calculated per µL of each promoter library, then 10^7^ cells per promoter were mixed and stored at -80 °C. A total of 10^8^ cfu were inoculated per 5 mL experiment.

### Oxygen exposure experiments

Prior to inoculation, LB medium containing 50 mM sodium lactate and 50 mM sodium fumarate was degassed in an anaerobic hood for 24 hours. The aerobic and anaerobic TraDIS-*Xpress* library stocks were defrosted on ice, 5mL LB with 50 mM sodium lactate and 50 mM sodium fumarate were inoculated with 10^8^ CFU of transposon insertion mutants, then incubated at 37 °C for 20 hours either aerobically (shaking incubator 120 rpm) or anaerobically in a TriGas anaerobic hood (Concept 1000). A total of 3 biological replicates were used for each of the controls and exposures. The cultures were harvested by centrifugation at 3,800 × g, and the pellets were resuspended in 200 µl DNA/RNA Sheild (Zymo) and stored at -20 °C prior to DNA extraction. Growth curves of the TraDIS-*Xpress* libraries were carried out in polystyrene 96 well plates (Greiner) using LB supplemented with 50 mM sodium lactate and 50 mM sodium fumarate, inoculated as stated previously. The plates were sealed with gas permeable seals (Moisture Barrier Seals, Azenta Life Sciences) and incubated in a LogPhase 600 (Agilent) at 30 °C with shaking at 500 rpm. Optical density was measured at 600 nm every 20 minutes. For anaerobic growth, the same process was carried out in an anaerobic hood (TriGas Concept 1000), media and plates were degassed for 24 hours, and the plates were sealed with non-porus plate seals (Microseal ’B’ Adhesive Seals, Bio-Rad). Analysis of the growth curve, including calculating area under the curve (AUC) and statistical t-test (Non parametric Mann-Whitney test), was carried in GraphPad Prism [v5.04] .

### DNA extraction

*S. oneidensis* cells were grown in LB (aerobic) or M72 (anaerobic) media, 500 µL were spun at 10,000 × g for 1 minute, the supernatant was removed and the cells were resuspended 200 µL in DNA/RNA shield (Zymo). For TraDIS library stocks, cells were taken directly from glycerol stocks to reduce freeze thaw cycles. A total of 10 µL of cells were taken and added directly to 200 µL of DNA/RNA shield (Zymo). All extractions were carried out using *Quick-*DNA Miniprep Kit (Zymo) according to the manufacturer’s protocol. All DNA was quantified using Qubit dsDNA HS (Invitrogen) and normalised to 10 ng/µL.

### Sequencing

DNA extracted from the aerobic base library was normalised to 11.1 ng/μl and 5 μl of this was tagmented using the MuSeek DNA fragment library preparation kit (ThermoFisher, USA). The tagmented DNA was purified using KAPA Pure Beads (Roche, Switzerland), and DNA-transposon junctions were enriched by PCR using a biotinylated primer specific to the transposon ([Btn]GGCAGTTATTGGTGCCCTTAAACGC) and for the tagmented ends of DNA (CGCGTTTTTCGTGCGTCAGTTCA), using KAPA 2G HotStart ReadyMix (Roche, Switzerland). PCR products were purified with KAPA Pure Beads, then incubated for 4h with streptavidin beads (DynaBeads), to further enrich fragments containing the transposon. The bead-linked fragments were amplified with a second round of PCR using KAPA 2G HotStart ReadyMix, using barcoded primers to index the samples. Streptavidin beads were removed, and the resulting indexed PCR products were purified and size-selected using KAPA Pure Beads.

Due to discontinuation of the MuSeek product line, all other samples were prepared using the Illumina DNA prep (M) kit (Hill, Baker et al. 2026). In this case, 50 ng total DNA was tagmented in a 25 μl reaction volume using the bead-linked transposase. The bead-linked DNA fragments were then cleaned according to manufacturers instructions, and used in an indexing PCR with KAPA 2G Hot Start ReadyMix, with one barcoded primer binding to the transposon (GTTATCCCTATTTAGGTGACACTATAGAAG), and one binding to the i7 adapter sequence introduced during tagmentation (GTCTCGTGGGCTCGG). The spent beads were removed, and the PCR products purified using Sample Purification Beads (Illumina).

In all cases, indexed libraries were quantified using TapeStation (Agilent Technologies, USA), then sequenced using a NextSeq™ 500 High Output Kit v2.5 (75 cycles, MuSeek-prepared) or a NextSeq™2000 XLEAP-SBS reagent kit (100 cycles, Illumina-prepared).

### Libraries processing and plot file generation

QuaTraDIS (v1.4.0) (https://github.com/quadram-institute-bioscience/QuaTradis) was used in this study. QuaTradis builds upon the analytical approaches implemented in Bio-TraDIS (Barquist, Mayho et al. 2016) and AlbaTraDIS (Page, Bastkowski et al. 2020) to compare Tn mutant abundance between the control and stress conditions, with no comparison across libraries. Sequence reads from the range of promoter-containing libraries were concatenated to view all positions of transposon insertion. The MuSeek-prepared aerobic master library reads were called assigned genomic locations using the command “tradis pipeline create_plots” with the tagless implementation. Conversely, the Illumina-prepared samples (all other experiments) required the use of the tag TAGAAGAGATGTGTATAAGAGACAG. In all cases, the mapping score was set to 0 and all other parameters left at their default values, using BWA (Li and Durbin 2009) to align all samples to the reference genome of *S. oneidensis* (GCF_000146165.2) (Heidelberg, Paulsen et al. 2002). The mapping score was set to 0 while all other parameters were left at their default values. In cases of reads being mapped to multiple locations, as in the case of *tnpA* (see Supplementary Tables 4 and 5), the reads were assigned to a random location. To acknowledge this limitation, we avoid discussion of the importance of such genes under the tested conditions. This plot file generation was performed on both single sample reads, and concatenated base library reads, where the reads from libraries containing the different outward-transcribing promoters in the transposons were combined. Plot files generated for samples using the Illumina library preparation required inverting, due to the primer orientation being the reverse of the MuSeek preparation method, the script for which is available [GitHub Gist: <u>91652449033b7f77a73011524070206c</u>]. To remove whole genome sequence bleed through the Illumina-prepared samples, plot files were subsequently filtered using Pandas [v3.0.1] (The pandas development team 2026) [GitHub Gist: <u>98b47a0e8d5fc0050ba40344c5a7e8d4</u>] to remove insertion sites where the number of reads assigned accounted for less than 10% of the mean reads per position. Once filtering was complete, the new UIS was noted. Plot files were visualised in Artemis software (Carver, Berriman et al. 2008).

### Pairwise sample comparison and essentially analysis

The QuaTraDIS command “tradis pipeline compare” (default settings) was used to determine changes in mutant abundance between aerobic or anaerobic library control conditions (aerobic and anaerobic, respectively) and stressed conditions (anaerobic and aerobic, respectively). In all cases, ‘control’ or ‘condition’ files were generated using three biological replicates. Within this pipeline essential gene lists were generated. Essentiality analysis follows the approach for determining essentiality for TraDIS data as implemented in BioTraDIS (Langridge, Phan et al. 2009, Barquist, Mayho et al. 2016). Insertion indices (a measure of insertion frequency accounting for gene length) were generated for every annotated gene in the reference sequence, and gamma fits were used to statistically call a change point where a gene is considered “essential” or “ambiguous”. These were 0.01 and 0.017 for the aerobic library and 0.0101 and 0.017 for the anaerobic library, respectively. Further gene-level analyses were performed using BioCyc (Karp, Billington et al. 2019),and pathway enrichment analysis was conducted using STRING (Szklarczyk, Kirsch et al. 2023). ORFs were identified using ORFfinder (https://www.ncbi.nlm.nih.gov/orffinder/), searching for only ATG start codons with a minimum ORF length of 75 nt (default settings).

### Generalised linear model analysis

To investigate the effects of oxygen availability on gene fitness, transposon insertion read counts from aerobic and anaerobic TraDIS libraries were analysed using generalised linear models (GLMs) implemented in the R package edgeR (version 4.8.2; Chen, Chen et al. (2025)). Gene-associated insertion read counts were combined across samples, excluding 5′ and 3′ gene-end regions, and genes with a total read count of 10 or fewer were removed. Read counts were normalised using trimmed mean of M-values (TMM) normalisation, and a negative binomial GLM was fitted using quasi-likelihood methods, incorporating library origin, oxygen availability and their interaction.

Quasi-likelihood F-tests were used to identify genes showing significant differences in insertion mutant abundance between aerobic and anaerobic growth conditions within each library, as well as genes exhibiting different responses to oxygen availability between the two libraries. Statistical significance was defined using a Benjamini–Hochberg false discovery rate (FDR) threshold of 0.05.

For each comparison, the 150 most significant genes were selected based on FDR and visualised as heatmaps (Figures 3 and 4). Heatmaps were generated using log2 counts per million (logCPM) of insertion-associated sequencing reads, with values scaled by gene to highlight relative differences in mutant abundance across samples.

## Supplementary Data

Supplementary Table 1. Primers used for the construction of pGS_Tn5Cam_px plasmids.

Supplementary Table 2. QuaTraDIS STATS output for the concatenated aerobic and anaerobic libraries (https://github.com/quadram-institute-bioscience/QuaTradis).

Supplementary Table 3. Complete essential and non-essential gene list for the aerobic and anaerobic TraDIS-*Xpress* libraries, compared to the published aerobic TIFA library (Yang, Krumholz et al. 2014). Output from QuaTraDIS (https://github.com/quadram-institute-bioscience/QuaTradis). E – Essential (green), N – Non-essential (grey), A-Ambiguous (yellow), genes that change essentially between conditions are indicated as red font.

Supplementary Table 4. Comparison of essential genes between the aerobic and anaerobic TraDIS-*Xpress* libraries.

Supplementary Table 5. QuaTraDIS comparison analysis after growing the aerobic and anaerobic TraDIS-*Xpress* libraries in the presence and absence of oxygen.

Supplementary Table 6. Summary of genes with a significant logFC in Tn insertion mutant abundance from Supplementary Table 5.

Supplementary Information containing Supplementary Figures 1-11.

## Data Access

The datasets generated and analysed in this study are all available in the NCBI SRA under the accession number PRJNA1575674.

## Funding

The authors gratefully acknowledge the support of the Biotechnology and Biological Sciences Research Council (BBSRC); this research was funded by the ELEMENTAL Hub [BB/Y008456/1] and EB-Mind [BB/Y008448/1] projects awarded to Ian Charles, Jonathan Lloyd, Tom Clarke, and Mark Webber. This research was funded by the BBSRC Institute Strategic Programme Microbes and Food Safety BB/X011011/1 and its constituent project(s): BBS/E/QU/230002C (Theme 3, Flexible capabilities to reduce food safety threats and respond to national needs).

## Acknowledgments

The authors gratefully acknowledge the Quadram Institute Bioscience Core Sequencing Team, Core Bioinformatics Team and Core Laboratory Technician Team for their help and support.

## Notes

https://www.ncbi.nlm.nih.gov/bioproject/PRJNA1575674

### Competing Interest Statement

The authors have declared no competing interest.

