## Supplementary Information for "Comparison of conditionally important genes for aerobic and anaerobic growth of *Shewanella oneidensis* MR-1"

### The genomics of *Shewanella oneidensis* grown aerobically verses anaerobically.

Heather Felgate 1,2

And Leanne Sims 1,2

And Robin Dawson 1,2

Sarah Bastkowski 1,2

Tom Clarke 2,3

Muhammad Yasir 1,2

Claire Hill 1,2

Martin Warren 1,2

Ian Charles 1,2

Jonathan Lloyd 5

Mark A. Webber* 1,2,4

*mark.webber@quadram.ac.uk

##### Affiliations

1. Quadram Institute, Norwich.

2. Centre for Microbial Interactions, Norwich.

3. University of East Anglia, School of Biological Sciences, Norwich.

4. University of East Anglia, School of Medicine, Norwich

5. University of Manchester, School of Natural Sciences, Manchester.

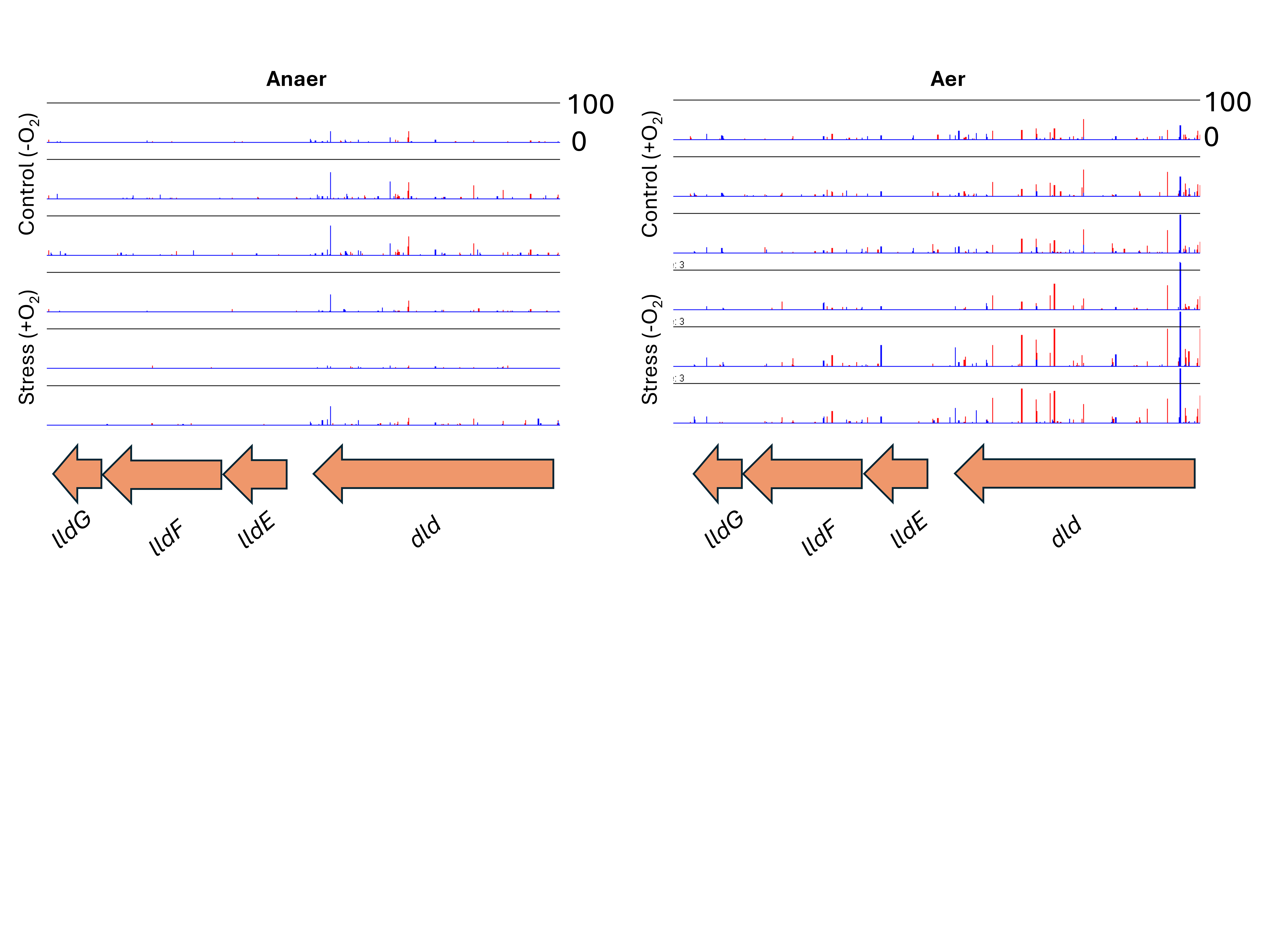

Supplementary Figure 1. QuaTraDIS plots showing Tn insertions in the L- and D-lactate dehydrogenase codings region in the anaerobic (left) and aerobic (right) TraDIS-*Xpress* libraries grown in the presence or absence of oxygen. Blue and red indicate transcription to the left or right, respectively, from the Tn-delivered promoter. The scale reflects read counts.

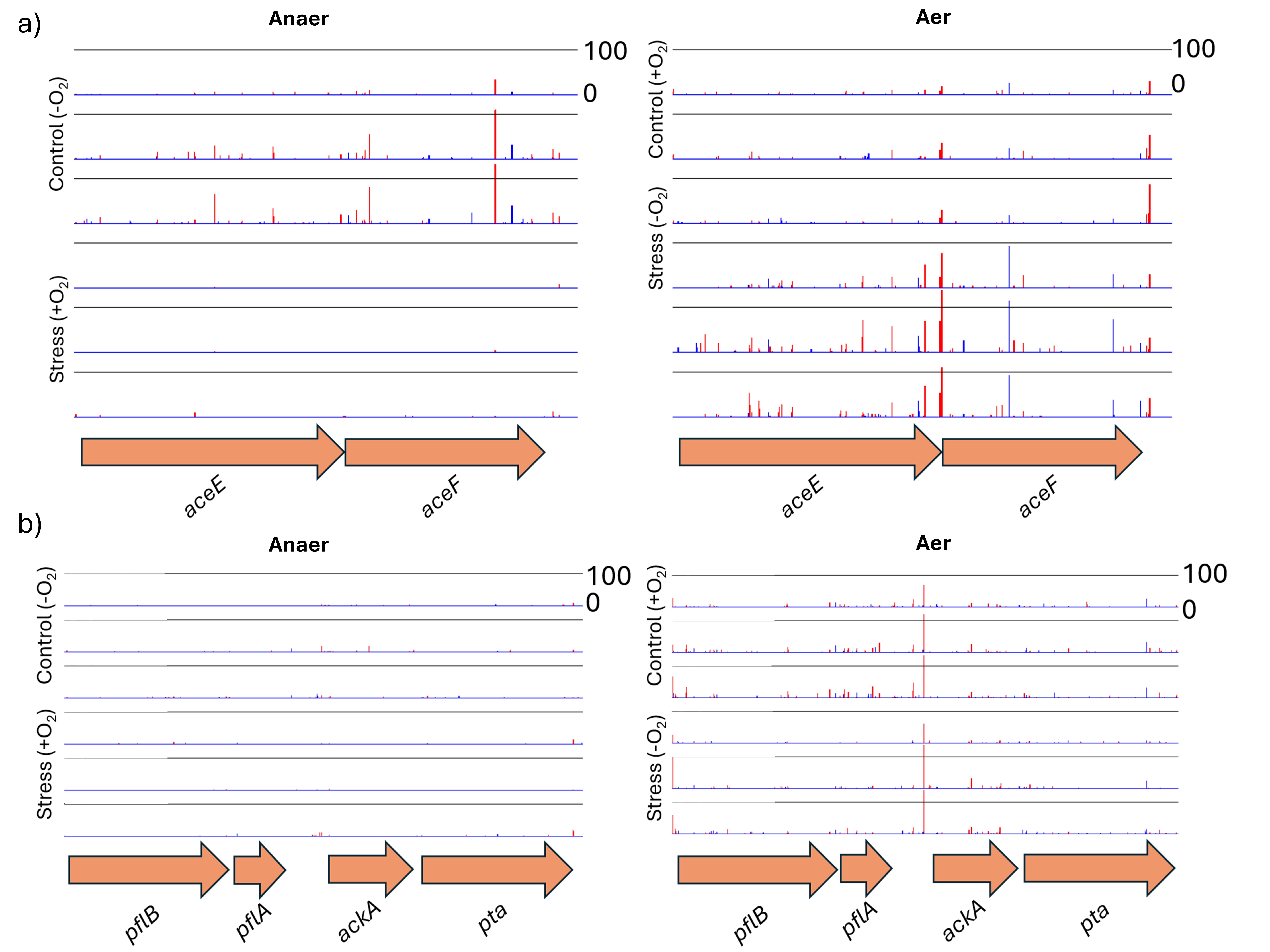

Supplementary Figure 2. QuaTraDIS plots showing Tn insertions in the pyruvate metabolism genes (a. *aceEF,* b. *pflAB, ackA, pta*) in the anaerobic (left) and aerobic (right) TraDIS-*Xpress* libraries grown in the presence or absence of oxygen. Blue and red indicate transcription to the left or right, respectively, from the Tn-delivered promoter. The scale reflects read counts.

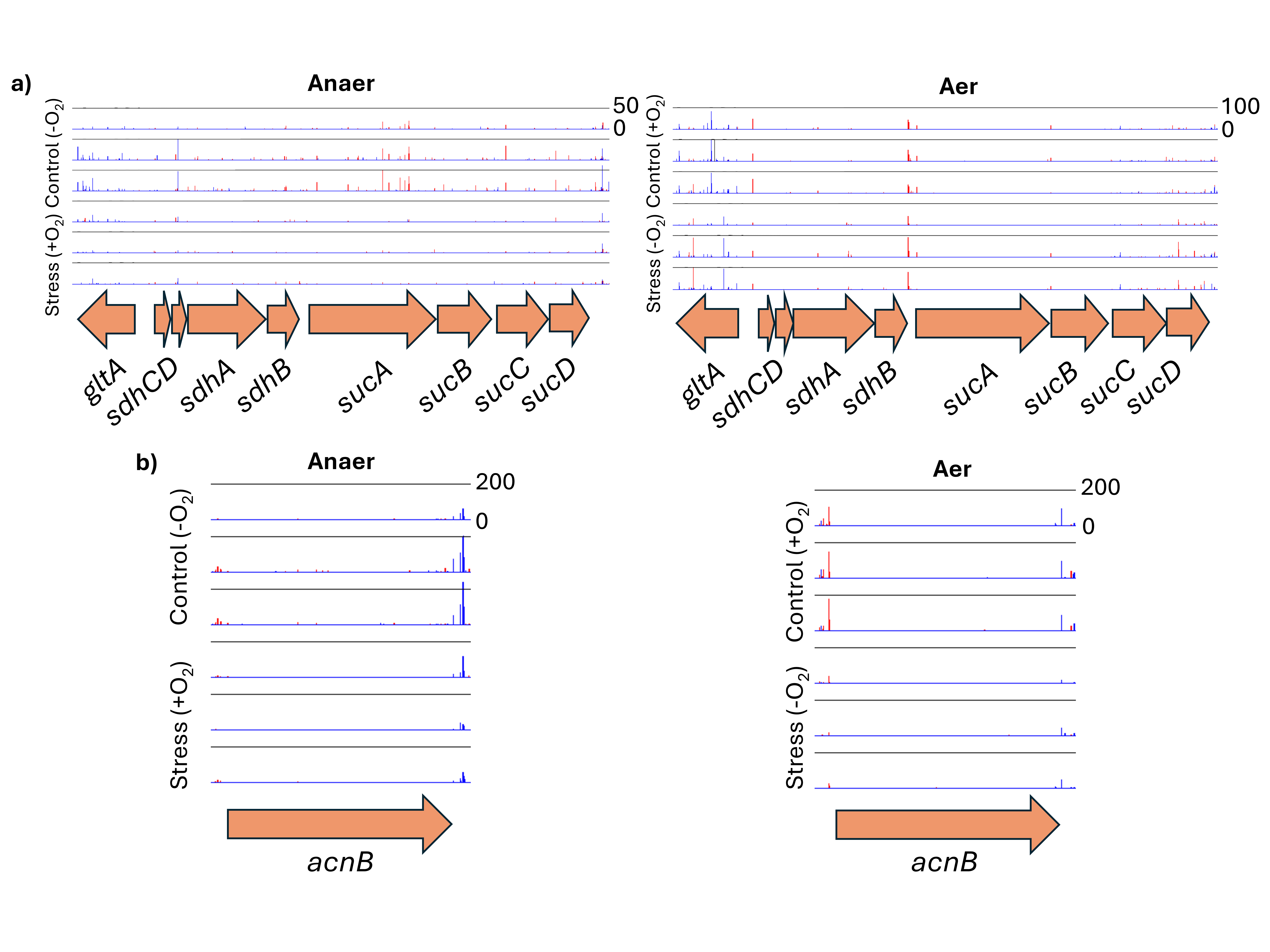

Supplementary Figure 3. QuaTraDIS plots showing Tn insertions in the TCA cycle-encoding genes (a. *gltA* – *sucD,* b. *acnB*) in the anaerobic (left) and aerobic (right) TraDIS-*Xpress* libraries grown in the presence or absence of oxygen. Blue and red indicate transcription to the left or right, respectively, from the Tn-delivered promoter. The scale reflects read counts.

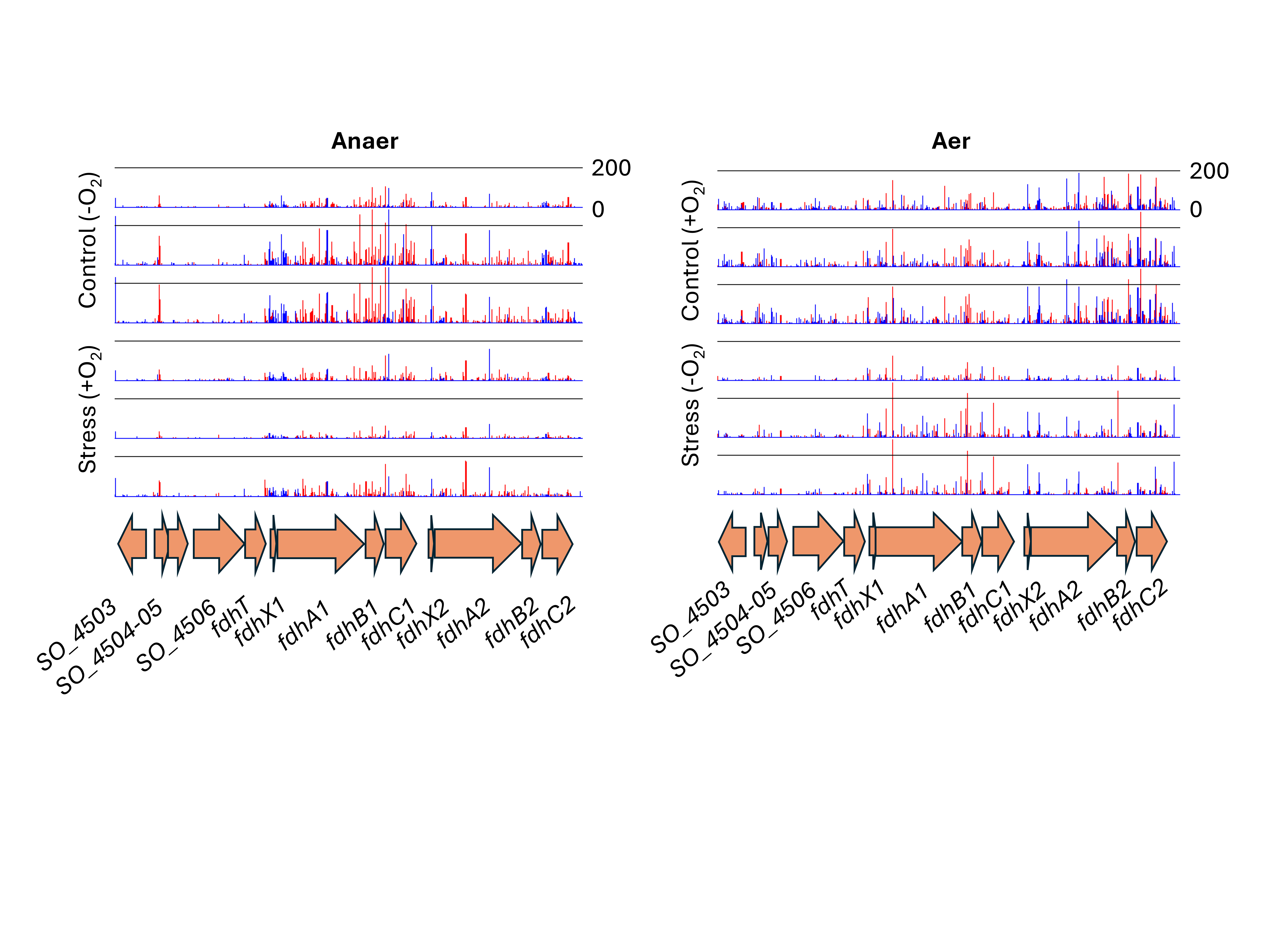

Supplementary Figure 4. QuaTraDIS plots showing Tn insertions in the formate dehydrogenase coding regions (*fdh1 & fdh2*) in the anaerobic (left) and aerobic (right) TraDIS-*Xpress* libraries grown in the presence or absence of oxygen. Blue and red indicate transcription to the left or right, respectively, from the Tn-delivered promoter. The scale reflects read counts.

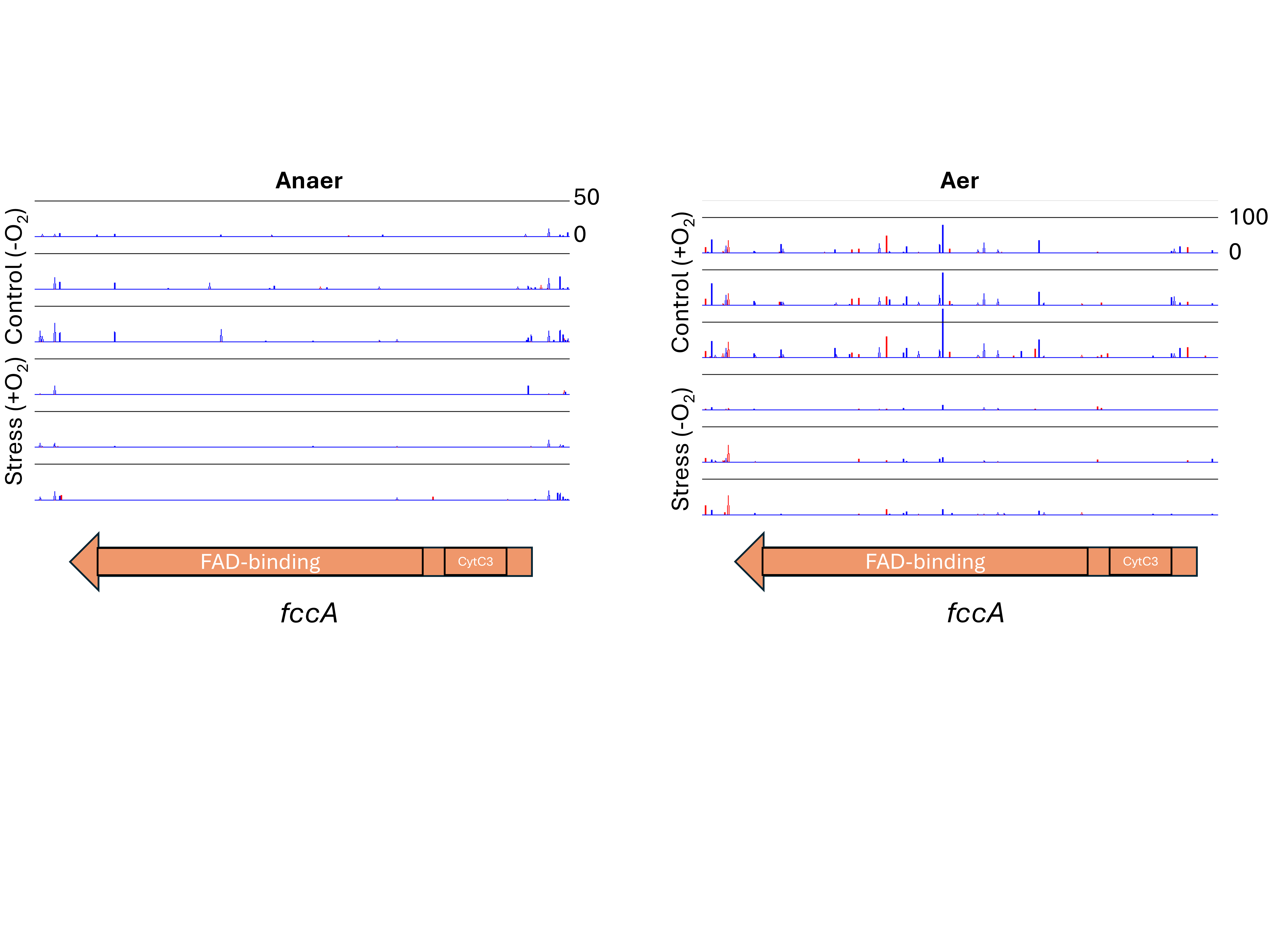

Supplementary Figure 5. QuaTraDIS plots showing Tn insertions in the *fccA* encoding region in the anaerobic (left) and aerobic (right) TraDIS-*Xpress* libraries grown in the presence or absence of oxygen. Blue and red indicate transcription to the left or right, respectively, from the Tn-delivered promoter. The scale reflects read counts.

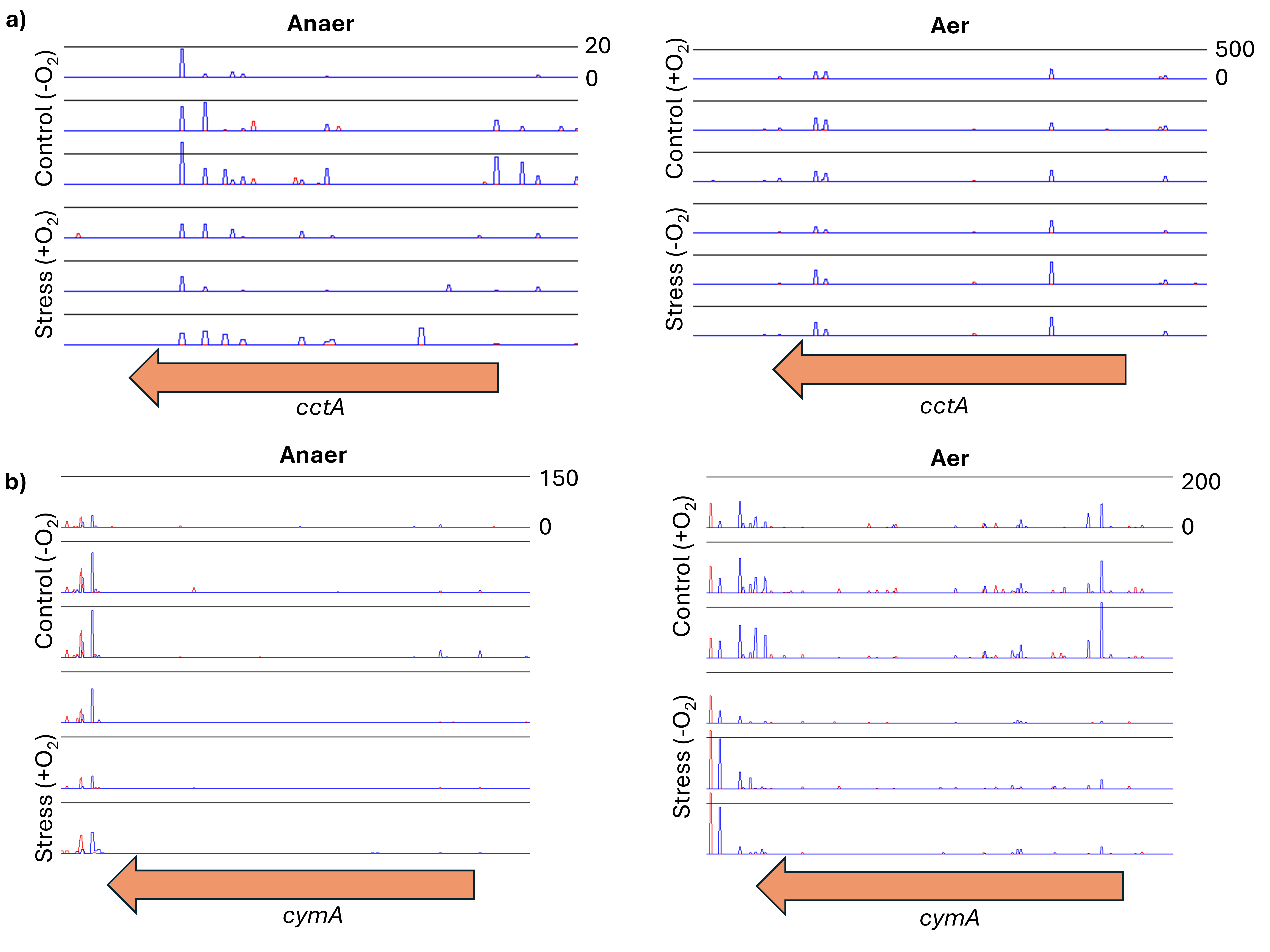

Supplementary Figure 6. QuaTraDIS plots showing Tn insertions in the periplasmic cytochrome encoding regions (a. *cctA* and b. *cymA*) in the anaerobic (left) and aerobic (right) TraDIS-*Xpress* libraries grown in the presence or absence of oxygen. Blue and red indicate transcription to the left or right, respectively, from the Tn-delivered promoter. The scale reflects read counts.

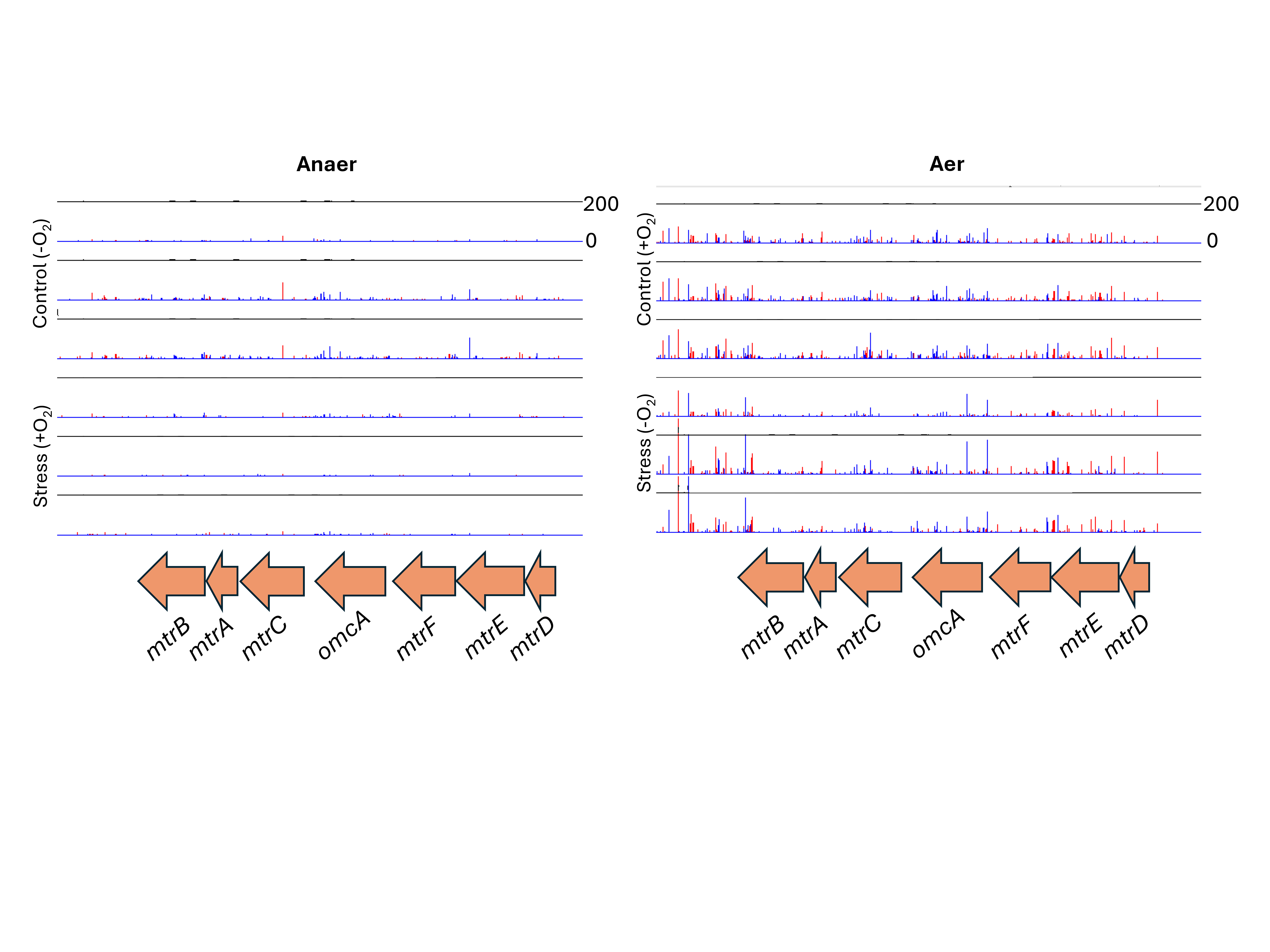

Supplementary Figure 7. QuaTraDIS plots showing Tn insertions in the *mtr* coding regions in the anaerobic (left) and aerobic (right) TraDIS-*Xpress* libraries grown in the presence or absence of oxygen. Blue and red indicate transcription to the left or right, respectively, from the Tn-delivered promoter. The scale reflects read counts.

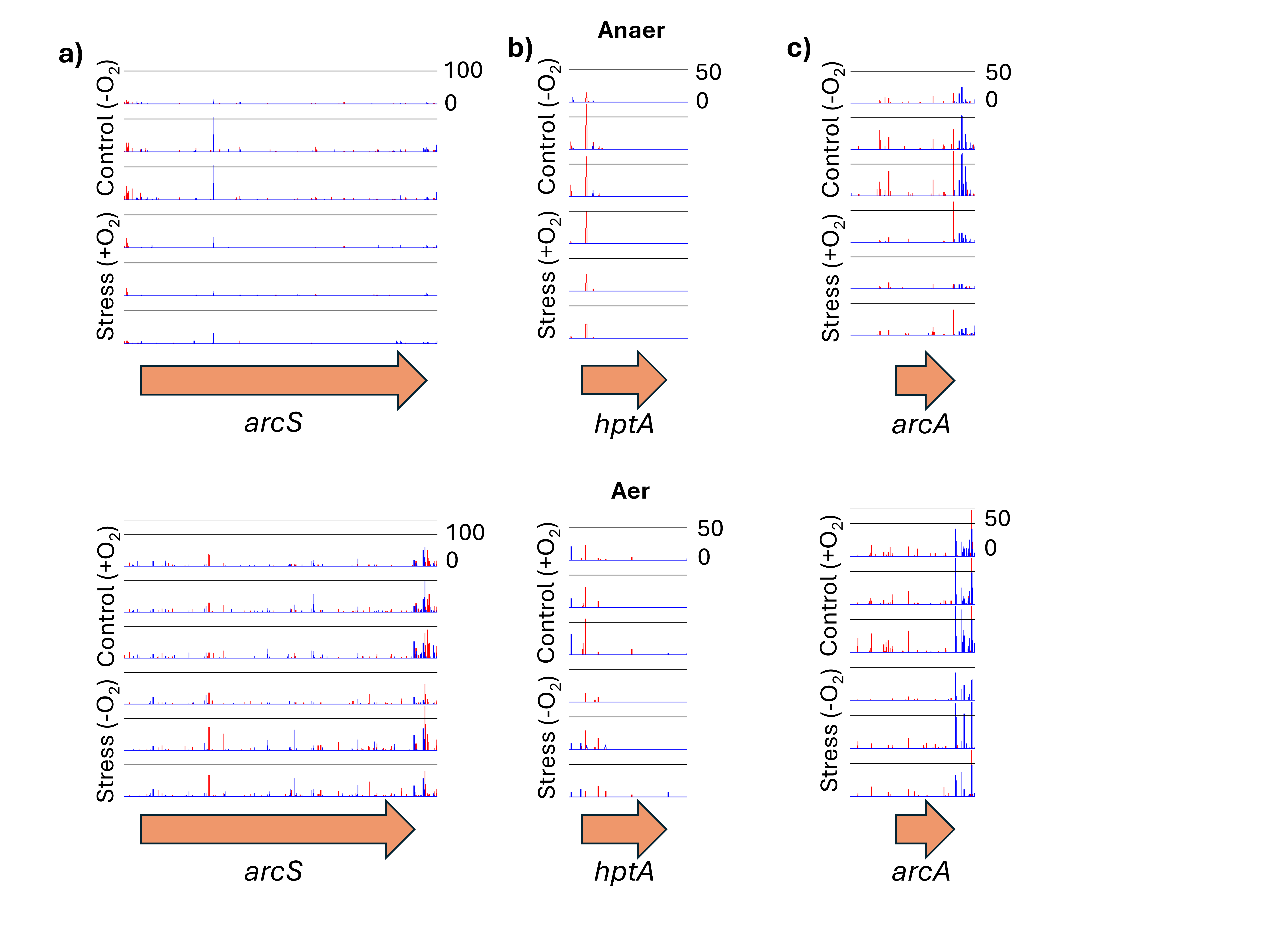

Supplementary Figure 8. QuaTraDIS plots showing Tn insertions in the Arc regulatory system (a. *arcS,* b. *hptA*, c. *arcA*) in the anaerobic (above) and aerobic (below) TraDIS-*Xpress* libraries grown in the presence or absence of oxygen. Blue and red indicate transcription to the left or right, respectively, from the Tn-delivered promoter. The scale reflects read counts.

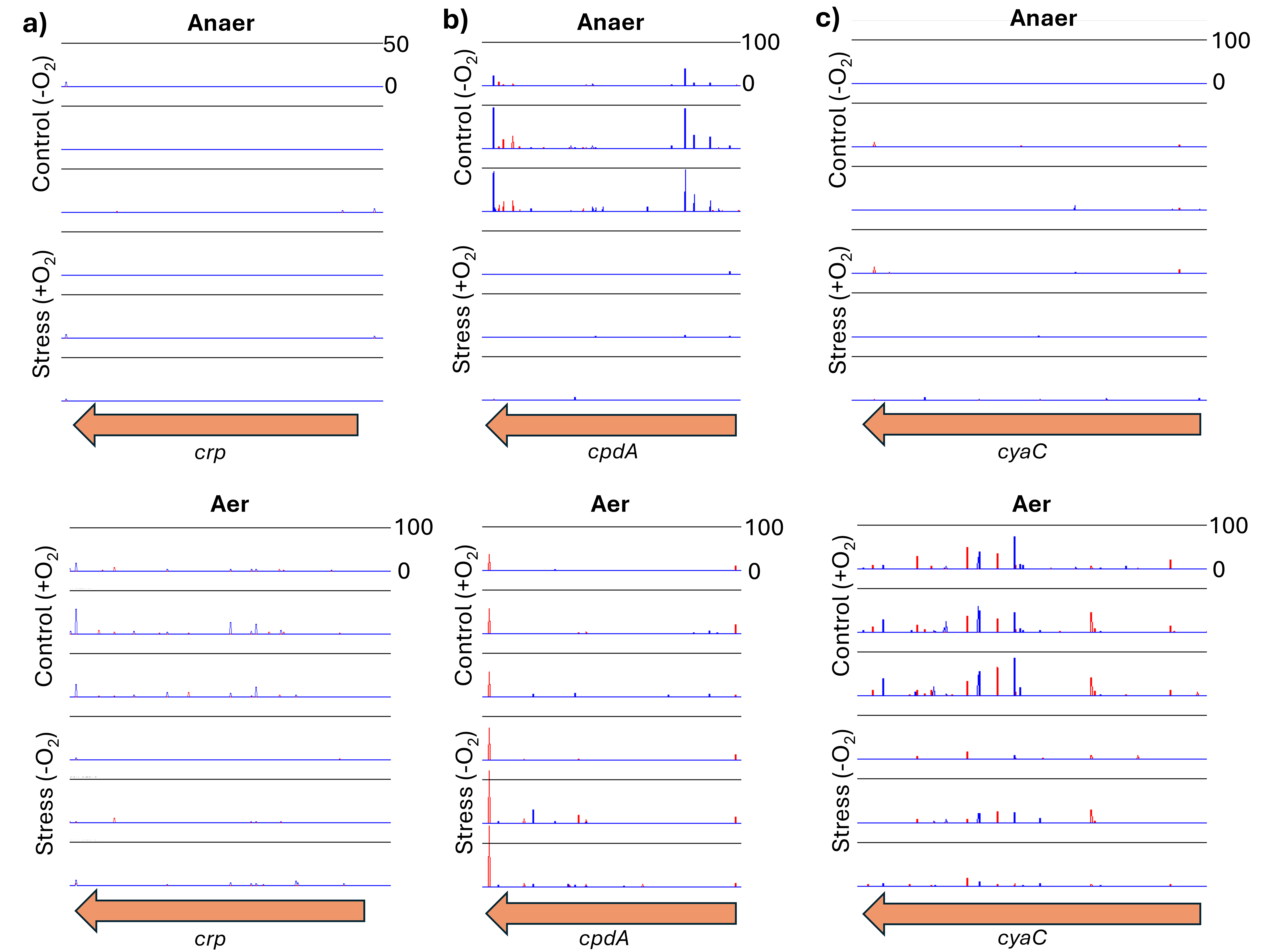

Supplementary Figure 9. QuaTraDIS plots showing Tn insertions in the a) *crp*, b) *cpdA*, and c) *cyaC* coding regions in the anaerobic (above) and aerobic (below) TraDIS-*Xpress* libraries grown in the presence or absence of oxygen. Blue and red indicate transcription to the left or right, respectively, from the Tn-delivered promoter. The scale reflects read counts.

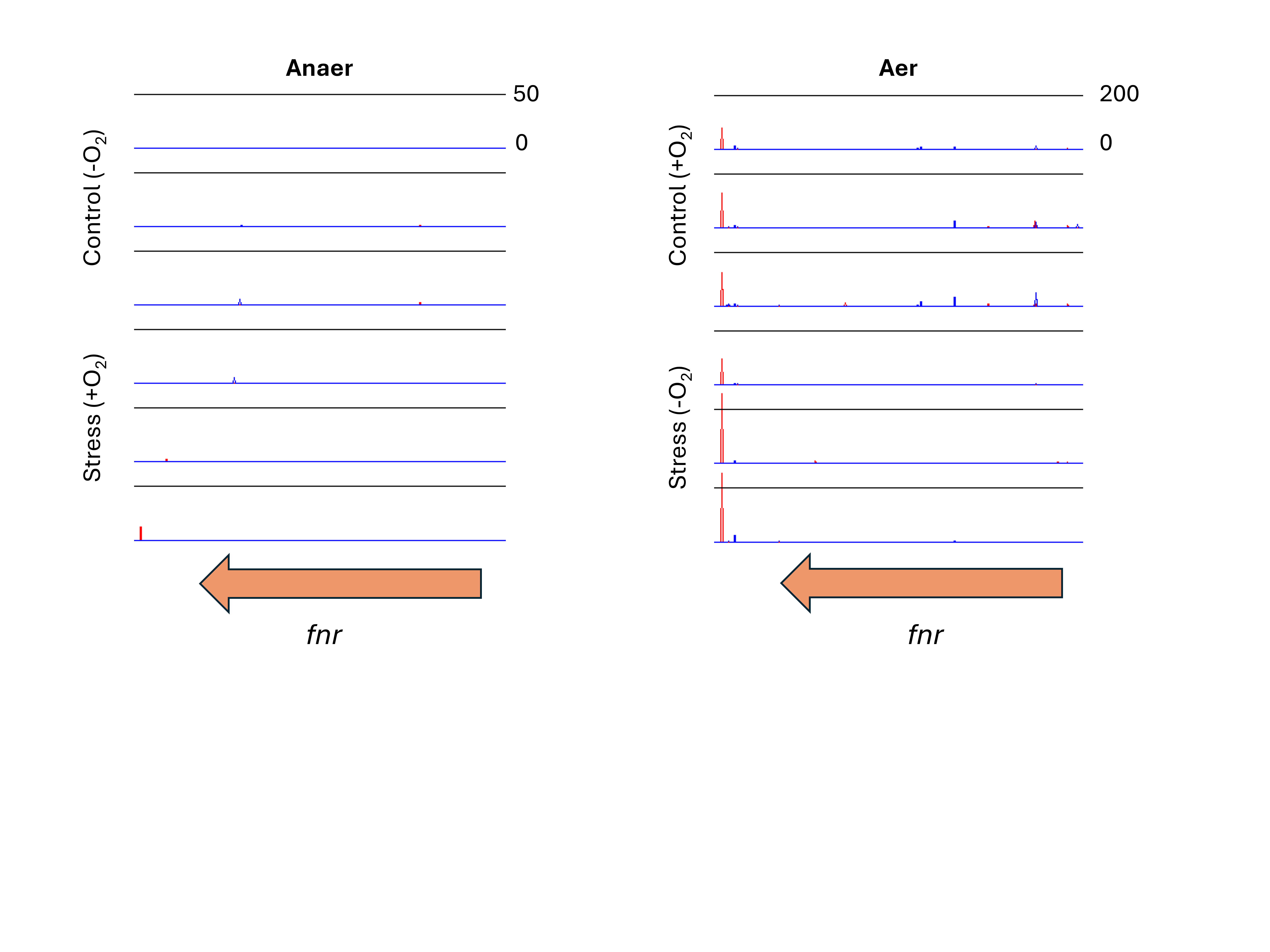

Supplementary Figure 10. QuaTraDIS plots showing Tn insertions in the *fnr* coding region in the anaerobic (left) and aerobic (right) TraDIS-*Xpress* libraries grown in the presence or absence of oxygen. Blue and red indicate transcription to the left or right, respectively, from the Tn-delivered promoter. The scale reflects read counts.

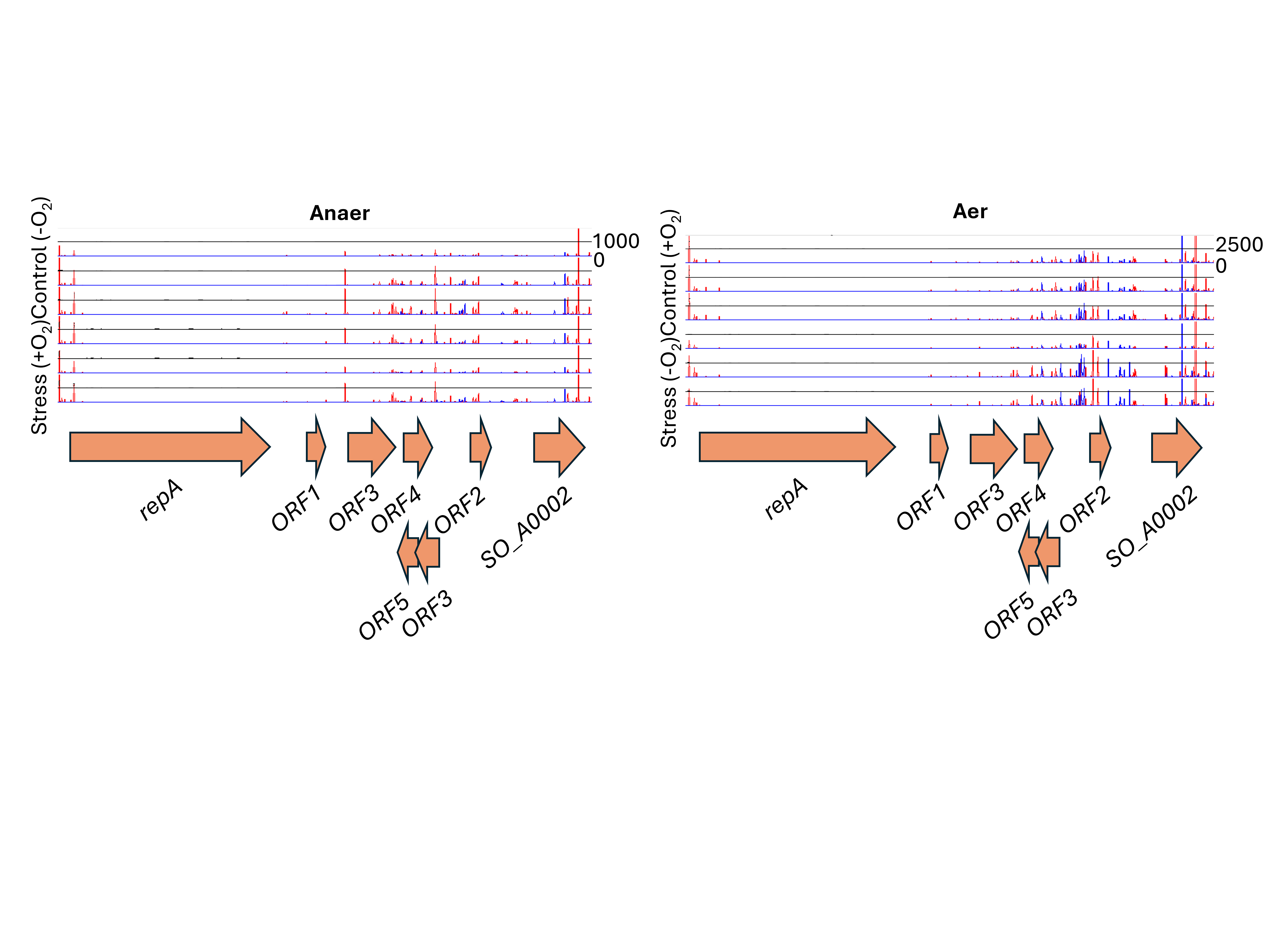

Supplementary Figure 11. QuaTraDIS plots representing Tn insertion mutants in *repA*, *SO_A0002*, and the intergenic space between these genes on the MR-1 megaplasmid. Putative ORFs, identified by ORFfinder, have been labelled accordingly. Blue and red indicate transcription to the left or right, respectively, from the Tn-delivered promoter. The scale reflects read counts.
